# Sensory receptor diversification in octopus

**DOI:** 10.64898/2026.12.21.774954

**Authors:** Pablo S. Villar, Hao Jiang, Rishav Mitra, Hugo Le Roy, Sonia Murthy, Agnese Seminara, Ryan E. Hibbs, Nicholas W. Bellono

## Abstract

Chemoreceptors are the largest family of genes in animals and mediate the detection of a nearly infinite chemical space across environments. Octopuses have a relatively small family of chemoreceptor genes called chemotactile receptors (CRs) that enable “taste by touch” exploration of marine surfaces for predation, parental care, and mating^1–3^. Here, we show that CRs form diverse homomeric and heteropentameric ion channels, generating an immense diversity of receptor complexes that rivals the number of chemoreceptors generated through gene expansions across animals. We show that CRs arose through duplication of ancestral neurotransmitter receptor genes with a conserved tandem array organization that generates combinatorial co-expression patterns across sensory cells. These findings stand in contrast to the one receptor-per-cell rule observed in many other chemosensory systems. Co-expression of CRs leads to heteromerization, which modifies the subunit interface and ligand binding site for signal detection, thereby expanding the breadth of octopus arm sensation and information coding. Subunit heteromerization additionally alters the ion channel pore, tuning the signals transmitted to the nervous system upon encountering specific environmental cues. These findings reveal a previously unrecognized evolutionary path and molecular logic for the diversification of sensory receptors that is well-suited to the peripherally distributed octopus nervous system.

## Introduction

The ability to sense specific chemicals within complex environments is essential for finding food, mates, and avoiding danger^4^. Indeed, genes for chemoreceptors often represent the largest families in animals, reflecting the fitness advantage of precise chemical detection and its importance in adaptive radiation and the generation of biodiversity^5–7^. Octopuses diversified from deep sea relatives with large nervous systems and use “taste-by-touch” chemotactile arm sensation to sample benthic environments and compete within shallow coastal zones^8–11^. Chemotactile receptors (CRs) are a relatively small family of cephalopod-specific receptors that evolved from ancestral nicotinic acetylcholine receptors and assemble into pentameric ligand-gated ion channels^1^. These receptors mediate contact-dependent detection of poorly soluble compounds on the surface of prey, progeny, and reproductive organs^2,3,12,13^. Therefore, CRs represent a remarkable evolutionary innovation and robust framework for probing the rules governing sensory receptor diversification and function within a lineage of animals spanning diverse habitats and lifestyles. Here, we leveraged the octopus CR system, integrating spatial transcriptomic, chromatin-accessibility sequencing (ATAC) in single nuclei, and physiological, structural and mathematical approaches to investigate how new sensory systems evolved and diversified to enable new behaviors. We uncover that CRs arose from neurotransmitter receptor gene duplication and assemble into structurally and functionally diverse ion channel complexes that detect and transduce distinct signals within the distributed peripheral octopus nervous system. These findings reveal a unique molecular logic for the evolution of chemosensory processing of environmental stimuli.

## Results

### Octopus arms as an evolutionary novelty for chemical sensing

To understand the evolution of chemotactile sensation in the octopus, we first analyzed the emergence of arm sensory function. Shallow-water octopuses use their arms to actively probe surfaces for prey, whereas an early-diverging relative of octopuses, the deep-sea vampire squid (*Vampyroteuthis infernalis*), uses a retractile filament and webbed arms to filter and funnel small prey toward its beak (**Fig. 1A, B, Extended Data Fig. 1A, B**)^8^. Arm sucker cups are the anatomical unit for sensation and the recently derived octopuses *Octopus bimaculoides* and *Octopus vulgaris* had significantly more suckers than deep-sea cephalopods *V. infernalis* and *Bathypolypus bairdii*, in agreement with previous descriptions (**Fig. 1C, Extended Data Fig. 1C**)^14,15^. Consistent with shallow-water octopus foraging for prey, we found that the coastal octopus *O. bimaculoides* could distinguish agar cubes solely based on the chemicals infused into them (**Fig. 1D**). Octopuses used their arms to accept neutral or appetitive stimuli and reject cubes containing aversive molecules. The decision to ingest cubes was only made after aversive stimuli were rejected and neutral or appetitive cues reached the beak (**Fig. 1D, E, Extended Data Fig. 1D, I, Extended Data Video 1**). Single molecules that were embedded within agar also evoked neuronal activity and behavior in isolated arms (**Fig. 1F, G, Extended Data Fig. 1E-H**). Thus, octopus arms serve as the first filter to explore, accept, or reject objects within an environment, well suited to exploring and avoiding danger within the cracks and crevices of the seafloor.

**Figure 1:**
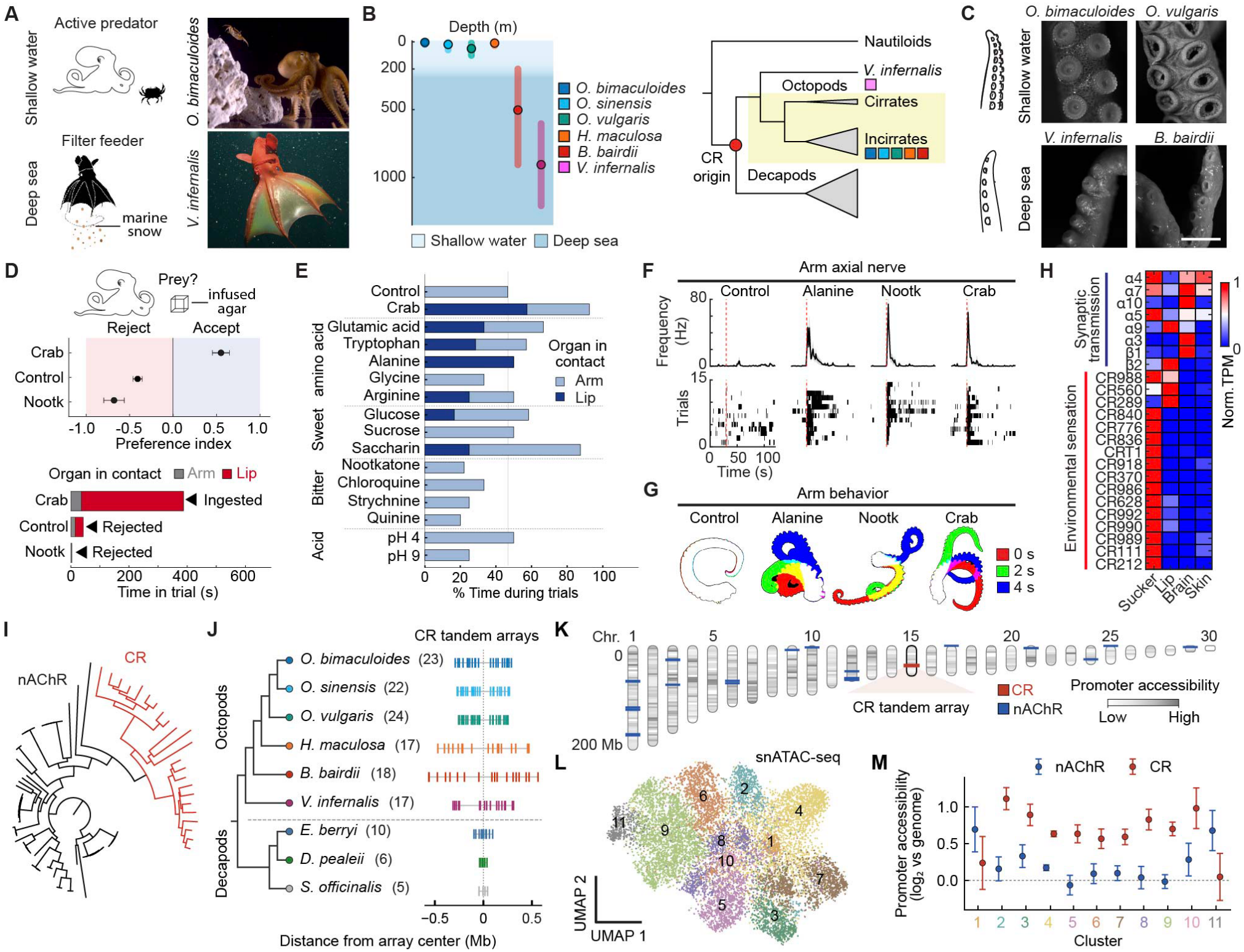
Evolution of chemotactile sensation in recently derived octopuses. **(A)** The California two-spot octopus (*Octopus bimaculoides*) lives in shallow coastal waters and uses active predation, whereas the deep-sea vampire squid (*Vampyroteuthis infernalis*) specializes in filter feeding. *V. infernalis* picture credit MBARI. **(B)** *Left*, ocean depths at which different cephalopod species live (data obtained from iNaturalist). *Right*, phylogeny of Cephalopoda including nautiluses as outgroup. CR origin is indicated with a red marker. (**C)** Images of shallow water (*O. bimaculoides* and *O. vulgaris*) and deep-sea (*V. infernalis* and *B. bairdii*) cephalopod arms. Scale bar= 4 mm. **(D)** T*op*, Quantification of time octopuses used their arms or beak to handle agar cubes that were infused in appetitive crab extract, the aversive molecule nootkatone, or control (DMSO). Preference index was determined by the time handling the cube over total time of the trial. (n= 8 animals). **(E)** Percentage of the total trial in which animals handled cubes infused with indicated molecules with their arms (light blue) or beak (blue). **(F)** *Ex vivo* axial nerve recordings from octopus arms. *Top*, spike frequency during chemical stimulation indicated by the red line. *Bottom*, spike raster plot over trials (n= 2 animals, 5 arms). **(G)** *Ex vivo* behavior of the octopus arm in response to alanine, nootkatone and crab extract. Color overlay represents time during stimulus application (n= 2 animals, 7 arms). **(H)** CR and acetylcholine receptor expression in sucker, lip, brain and skin measured by RNA-seq. Color scale= normalized transcripts per million (TPM). **(I)** Phylogenetic tree of *O. bimaculoides* nicotinic acetylcholine receptor (nAChR; black) and CR (red) proteins, showing that CRs form a single lineage derived from the nAChR family. **(J)** *Left*, phylogeny of the indicated species. *Right*, positions of CR genes relative to the center of each species’ tandem array; each tick is a CR gene, and the number of CR genes per species is shown in parentheses. **(K)** Positions of nAChR genes (blue) and the CR tandem array (red; chromosome 15) across the O. bimaculoides genome; chromosomes shaded by promoter accessibility (snATAC-seq, 2-Mb bins). **(L)** UMAP of 11,200 sucker epithelium nuclei colored by chromatin cluster. **(M)** Promoter accessibility of nAChR and CR genes in each chromatin cluster (pooled promoter fragments per gene, log_2_ relative to the genome average; mean ± s.e.m., bootstrap over nuclei; dashed line, genome average). CR > nAChR in 9 of 11 clusters (P = 0.018, paired Wilcoxon signed-rank test).

How did octopuses evolve the ability to use their arms to sample prey and avoid danger along marine surfaces? Arm suckers are enriched in CRs that evolved from ancestral nicotinic acetylcholine receptors, likely through retro-transposition and tandem duplication, and form a conserved array of 23 intronless genes on chromosome 15 (**Fig. 1H-K, Extended Data Fig. 2A-B**)^16^. Other sensory receptors, including olfactory receptors and cone opsins, are organized in tandem arrays and generally use locus-level regulatory mechanisms to ensure a one-receptor-per-cell rule that preserves cellular identity and sensory function^17–19^. To assess this rule for CRs, we profiled transcription and chromatin accessibility using strand-specific RNA-seq and single-nucleus ATAC-seq (**Fig. 1L, Extended Data Fig. 2C, D**). CR genes were selectively expressed in the sucker cup epithelium, with their promoters among the more accessible regions of the genome (**Fig. 1H, M, Extended Data Fig. 2E-G**). Unexpectedly, chromatin accessibility spanned multiple CR genes within individual nuclei, arguing against singular receptor choice (**Fig. 1L, M, Extended Data Fig. 2H, I**). In contrast, related nicotinic acetylcholine receptor genes were distributed across multiple chromosomes and had lower promoter accessibility in sucker cells, consistent with restricted expression (**Fig. 1K, M, Extended Data Fig. 2E, G**)^20^. Together, in contrast with many other sensory systems, these results predict CR coexpression within individual sensory cells and reveal a permissive regulatory strategy distinct from that of ancestral neurotransmitter receptors.

### CRs encode functionally distinct receptors

Based on broad sucker epithelium expression and promoter accessibility of the CR genes, we hypothesized that different CR genes encode distinct chemoreceptors that support broad molecular detection enabling sensation of diverse cues. Using calcium imaging as a readout for activity, we screened a panel of 1,280 biologically active compounds on heterologously expressed CRs. Expressed CRs exhibited a wide range of responsiveness, demonstrating that the CR tandem array encodes a family of functionally distinct receptors (**Extended Data Fig. 3A-C**). CRT1, CR840, CR888, and CR999 were the most responsive receptors and showed markedly different selectivity reflected by distinct ligand properties (**Fig. 2A, Extended Data Fig. 3D**). Uniform manifold approximation and projection analysis (UMAP) of physicochemical properties including molecular weight, hydrophobicity, and hydrogen-bond donor and acceptor revealed separation among ligands associated with different receptors (**Extended Data Fig. 3E, F**). Therefore, even just these four receptors exhibit partially overlapping yet distinct physicochemical profiles, suggesting that they make complementary contributions to the chemosensory repertoire.

**Figure 2:**
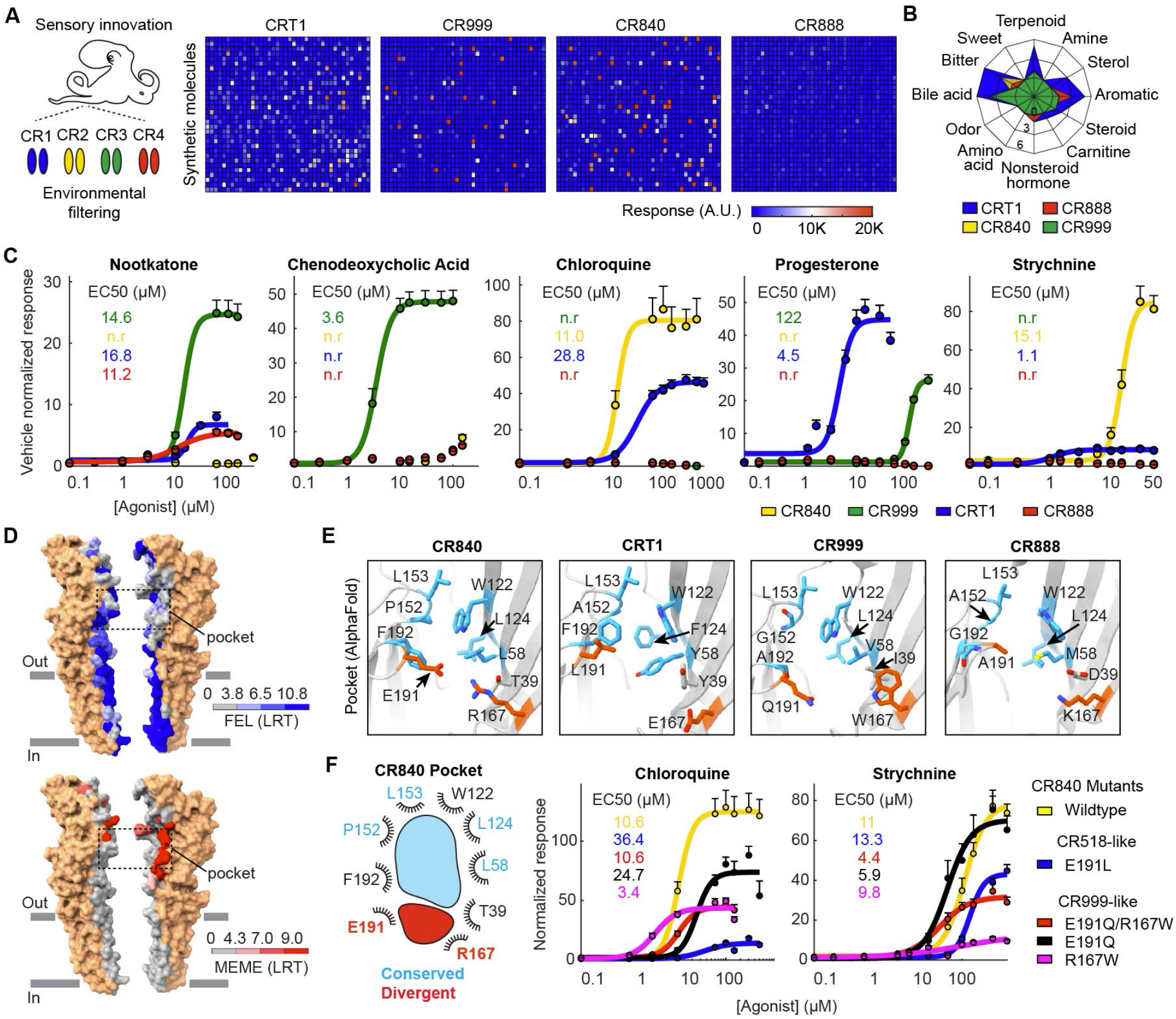
CRs are functionally distinct receptors. **(A)** Activity measurements in HEK293T cells expressing CRT1, CR999, CR840 and CR888 in response to a panel of 1280 synthetic molecules (30 µM). Heatmap represents maximal amplitude response to a single molecule. Color bar indicates fluorescence in arbitrary units. The complete list of hits is provided in **Supplementary Information Table 1. (B)** CR activity in response to molecules (80 at 100 µM) quantified by the increase in fluorescence of GCaMP6-expressing cells (n= 5−7 replicates). **(C)** Dose-response activity relationships for terpene (nootkatone), bile acid (chenodeoxycholic acid), bitter (chloroquine and strychnine) and steroid (progesterone) ligands for CRT1 (blue), CR840 (yellow), CR888 (red) and CR999 (green). n= 8−16 replicates; n.r= no response. **(D)** Predicted AlphaFold structure for a consensus cephalopod CR with conserved residues shown in blue and divergent residues in red. Conservation was assessed using the Fixed Effects Likelihood (FEL) method, whereas episodic diversifying selection was evaluated using the Mixed Effects Model of Evolution (MEME). Dotted line indicates orthosteric ligand-binding pocket. **(E)** AlphaFold alignment of the binding pocket for the CRs indicated on top. Black arrows indicate main conformational differences across receptors. **(F)** Dose-response relationships for wild-type CR840 and CR840 mutants carrying binding-pocket residues corresponding to those in CRT1 (E191L) or CR999 (E191Q, R167W, or the combined E191Q/R167W substitutions). n = 8–16 replicates.

This organization is consistent with the efficient-coding paradigm, in which ligand identity is represented by a complex pattern of receptor activation. CRT1 and CR888 are broadly tuned to behaviorally distinct classes of molecules, including representative compounds from bitter, hormonal, appetitive, and other categories, while CR999 and CR840 preferentially respond to bile acids and bitter compounds, respectively (**Fig. 2B, Extended Data Fig. 3G**). Dose-response relationships for these receptors with representative ligands determined distinct half-maximal effective concentrations and maximal responses, indicating that receptors are tuned to different molecules and together generate a complex combinatorial code (**Fig. 2C**).

What underlies differences in receptor sensitivity? Because the ligand-binding pocket of Cys-loop receptors lies at the subunit interface^21^, we analyzed how evolution has shaped residues that form this interaction. Surprisingly, we found that residues at the interface are highly conserved across CRs, except for the region that forms the ligand-binding pocket, which is under positive selection and exhibits distinct predicted ligand-binding amino acids (**Fig. 2D, E**). To test if divergence within the binding pocket confers selectivity, we replaced divergent residues of the bitter agonist receptor CR840 with those from CRT1 or CR999 and measured its dose-response to the bitter agonists chloroquine and strychnine (**Fig. 2F, Extended Data Fig. 3H**). We found that sculpting the CR840 binding pocket to match CRT1 or CR999 conferred associated ligand selectivity and affinity. These results suggest that the CR gene family generated differences in receptor sensitivity by diversifying key residues within the binding pocket while retaining a conserved subunit interface. Based on these findings, we hypothesized that expression of individual CR genes is associated with distinct cellular tuning properties, expanding the receptive field of the arm as a chemosensory organ.

### CRs form diverse ion channel complexes to mediate functional diversification

To next investigate CR expression within single sensory cells, we used multiplex RNA fluorescence *in situ* hybridization to simultaneously probe all CR genes in *O. bimaculoides* suckers (**Fig. 3A, Extended Data Fig. 4A-D**). Consistent with a permissive chromatin state (**Fig. 1**), we found remarkable diversity in coexpression patterns across cells, suckers and animals (**Fig. 3B-D**). In contrast to olfactory systems in which each sensory cell often expresses one receptor gene^18,22^, octopus suckers contained cells with either a single CR transcript or cells expressing numerous CRs, resembling the coexpression of clustered receptor genes in bitter taste cells and nematode chemosensory neurons^23–25^ (**Fig. 3E, F**). Individual suckers expressed hundreds of distinct gene patterns, demonstrating that a significant proportion of the overall receptor diversity is present even within a single sucker cup. Each sucker expressed both shared and sucker-specific patterns, suggesting potential sensory specialization (**Fig. 3E**). Some CRs were predominantly coexpressed with few other CRs, whereas others had many coexpression partners (Fig. 3F). To determine whether certain CR genes or gene combinations were more common among all observed patterns, we used K-means clustering that groups cells with similar expression profiles (**Extended Data Fig. 4E-G)**. This method identified cells characterized by expression of few CR genes (clusters 1, 3, and 8), and other groups of cells with promiscuous gene expression (cluster 5) (**Fig. 3G-I**). In addition, we observed cells dominated by the expression of single CR genes (clusters 2, 6, and 7). We then correlated a given cluster with its tissue location and found no spatial correlation in the position of cells assigned to a particular cluster within a sucker, indicating that there is no evident chemotopic map within or across suckers (**Fig. 3J**).

**Figure 3:**
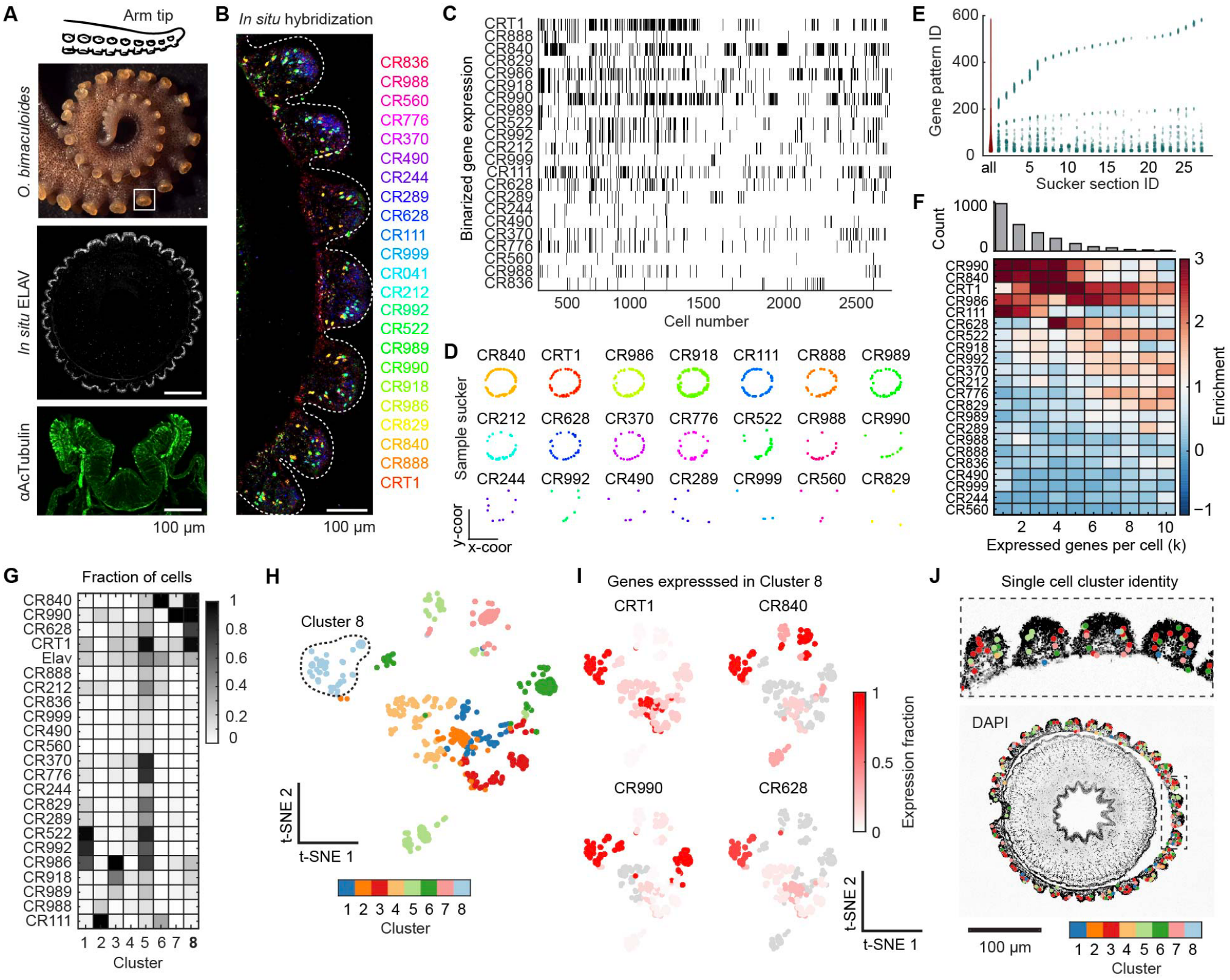
Octopus sensory cells coexpress CRs in diverse patterns. **(A)** *Top*, distal portion of an octopus arm. *Center*, fluorescent *in situ* hybridization staining of the neuronal marker gene ELAV in a single sucker cup sectioned parallel to the axial arm axis. *Bottom*, fluorescent immunostaining against the neuronal marker α-acetylated tubulin (αAcTubulin) in a transverse sucker section. **(B)** Fluorescence image of RNAscope HiPlex *in situ* hybridization experiment using 22 probes against CR genes. The color assigned to each transcript is shown on the right. **(C)** Raster plot with all neurons analyzed and binarized expression profile across all genes. (n= 3 animals, 6 experiments, 27 sections, 2545 cells). **(D)** X-Y localization of a given CR-expressing cell within a representative sucker section. **(E)** Dot plot showing the number of gene expression patterns observed in each sucker-cup section. Each pattern was assigned an ID, ranked by overall abundance, and its presence is indicated across all sections (red) or within individual sucker sections (green). **(F)** *Top*, histogram with number of coexpressed CR transcripts by *in situ* hybridization. *Bottom*, heatmap of enrichment probability of CR transcripts, where 1 represents no enrichment. **(G)** Matrix with fraction of cells expressing a given CR per cluster. Color bar indicates fraction of cells. **(H)** 2-D visualization of PCA analysis obtained from the cell expression distribution. Cells were clustered using K-means. Color bar indicates cluster identity. **(I)** Individual gene expression for CRT1, CR840, CR990 and CR628 in Cluster 8, as an example of the diversity of CR coexpression. **(J)** Overlay of a representative sucker epithelium section (DAPI) and the cluster identity of each chemosensory cell shows diversity across the sucker.

Considering this expression profile, we wondered if CR coexpression could lead to new physiological function^1^. Surprisingly, we found that coexpressing the broadly tuned CRT1 or CR999 with other CRs altered ligand response profiles and changed sensitivity and response efficacy to molecules that also elicit arm behavior (**Fig. 4A, B, Extended Data Fig. 5A-E, Extended Data Fig. 6**). Because CRs exhibit conserved interface residues, we next hypothesized that they could physically assemble into heteromeric complexes to alter the ligand-binding pocket, generating the observed non-monotonous ligand selectivity and sensitivity. Indeed, AlphaFold^26^ predicted similar confidence scores for homomeric and heteromeric CR assemblies, and coimmunoprecipitation demonstrated physical interaction between all tested subunits (**Fig. 4C-D**). These results suggest that coopting tissue-specific expression together with heteromerization, an ancestral biochemical property observed in the Cys-loop ion channel family, can drive the functional diversification of sensory receptors and may contribute to the emergence of new behaviors.

**Figure 4:**
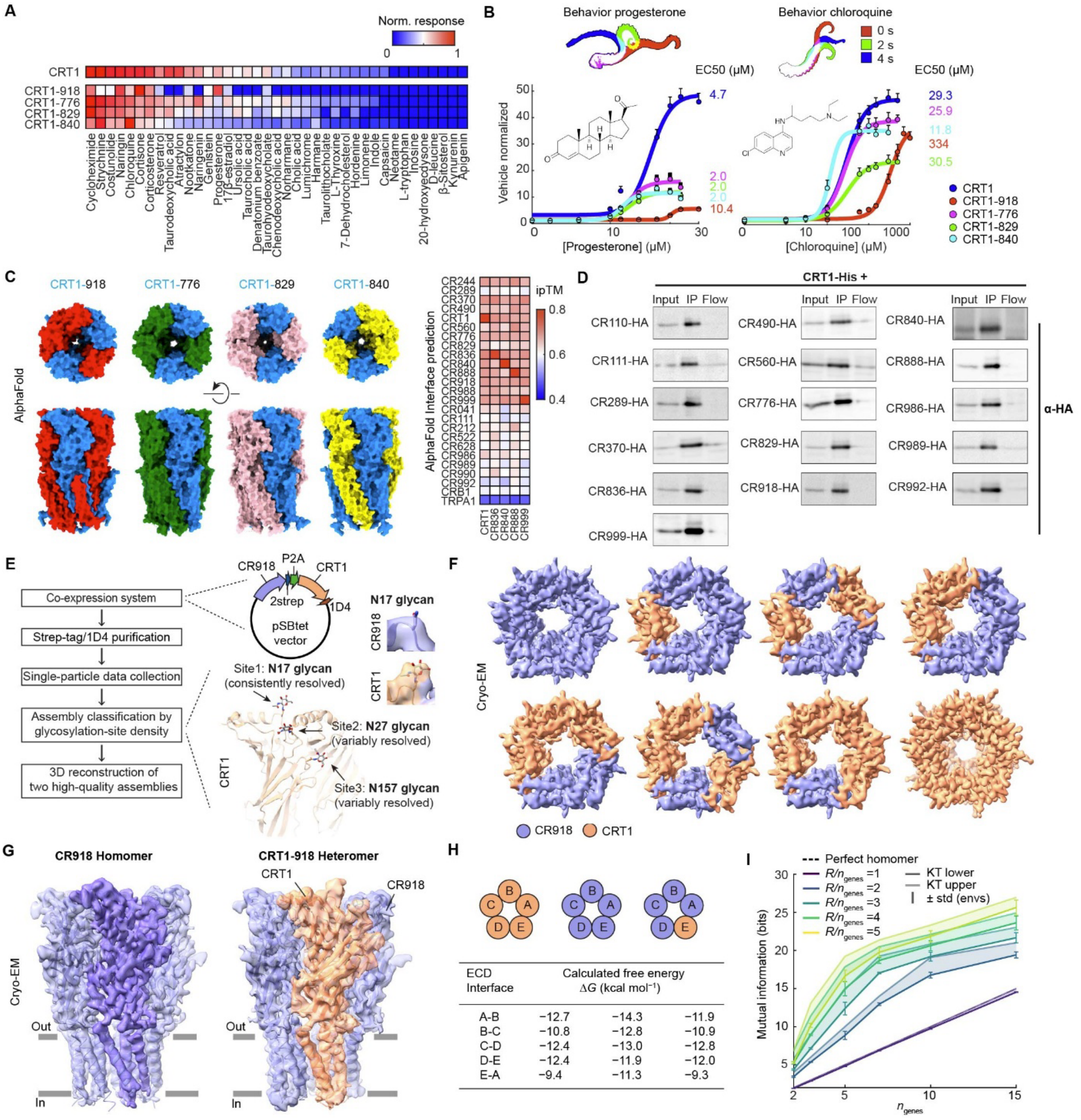
CRs form heteromeric ion channel complexes. **(A)** Activity measurements in HEK293T cells expressing CRT1 (*top*) or CRT1 and a second CR in response to a panel of 80 molecules (100 µM). Each heatmap value represents the maximal response to a given molecule. Only molecules that evoked a response at least in one receptor are shown. Color bar indicates normalized response. n= 4−6 replicates. **(B)** *Top*, autonomous behavior from severed octopus arms in response to the steroid progesterone and the bitter molecule chloroquine. *Bottom*, progesterone and chloroquine dose-response relationships in HEK293T cells transfected with one or two CR genes. n= 8−16 replicates. **(C)** *Left*, predicted AlphaFold structures for multimeric associations of CRT1 with CR918, CR776, CR829 and CR840. *Right*, interface predicted template modeling (ipTM) from AlphaFold multimer models obtained by folding multiple pairs of CRs. **(D)** CR complex pull-downs. HEK293T cells were cotransfected with CRT1-6xHis and a second CR gene tagged with HA and affinity purified using a nickel resin. Presence of pull-down complexes was assessed in a western blot against the HA-tag. **(E)** Workflow of protein purification and cryo-EM reconstruction. The glycosylated site N17 was consistently observed across particles and used to sort CRT1 from CR918. **(F)** Top views of cryo-EM density maps showing the octopus CRT1-918 receptor complex in multiple stoichiometric assemblies. CRT1 subunits are shown in red and CR918 subunits in blue. CRT1 homomer map is EMD-72977, associated with PDB 9YI4. **(G)** Lateral views of the cryo-EM density maps and atomic models of the CR918 homomer and the CRT1-918 heteromeric receptor complex assembled at a 1:4 stoichiometry. **(H)** Calculated interfacial free energies by PDBePISA for different interface classes, showing similarly favorable interactions across all interfaces. **(I)** Mutual information between the activation pattern and the input, versus the number of encoding genes (n_genes_) for a growing heteromerization index R/n_genes_, where R is the number of receptors. The entropy value was estimated using the Kolchinsky-Tracey (KT) lower and upper bound, whereas standard deviation was estimated on repeated runs.

We next used cryo-electron microscopy (cryo-EM) to resolve the structure of a heteromeric receptor formed by coexpressing CRT1 and CR918, which displays markedly altered response tuning relative to its homomeric counterparts (**Fig. 4E**). To isolate heteromers, the CR918 subunit was fused to a Twin-Strep tag, and the CRT1 subunit was linked with a Rho1D4 tag. Strep-tag affinity purification was then performed to enrich CR918-containing receptors, followed by Rho1D4-tag affinity purification to isolate receptors containing both subunits. Using single-particle cryo-EM data, initial subunit assignment following 3D classification was based on distinct glycosylation features in the ECDs of the two subunits and confirmed by side chain densities. Subsequently, based on the classification results of each individual subunit, particles were assigned into different pentameric assemblies (**Extended Data Fig. 7 and 8**). To our surprise, we found that coexpression resulted in ion channel complexes of nearly every possible stoichiometry (**Fig. 4F**). Free-energy values for all interfaces suggest energetically favorable interactions, indicating that diverse heteromeric complexes are stable and likely to form under physiological conditions (**Fig. 4G, H**).

Chemoreceptors exhibit lineage-specific gene expansions that correlate with disparate chemical environments^27^. In contrast, octopus CRs belong to a relatively small gene family whose members are coexpressed and assembled, increasing the diversity of structurally distinct receptors. To ask if this unique molecular logic could increase the chemosensory coding capacity of the system, we built a physical model of CRs by extending the Monod-Wyman-Changeux model^28^ for ligand gated ion channels and designed a model of the chemical environment that reproduces random encounters with ligands (*see Methods*). We then evaluated the coding capacity of a receptor array by quantifying the mutual information between the identity and concentration of a ligand and the response pattern of a set of receptors. We found that the maximum coding capacity of the system increases with heteromerization (**Fig. 4I, Supplementary Information**), demonstrating that multimeric associations can expand the coding capacity of a given set of receptors enabling higher extraction of environmental information.

### CR heteromerization shapes ligand binding and ion permeation

How does heteromeric assembly result in different chemosensory function? We next determined the cryo-EM structure of the CRT1-918 heteromer bound to progesterone, a high-affinity CRT1 ligand that elicits mating behavior and does not bind CR918^2^. In contrast to the CRT1-CRT1 interface, progesterone was absent at the CR918-918 interface in the heteromer structure, consistent with functional data from homomeric CRs (**Fig. 5A, B, Extended Data Fig. 9**). Importantly, we observed clear progesterone density at both heteromeric interfaces, CRT1-918 and CR918-CRT1, demonstrating that multimeric assembly of CR leads to functional ligand-binding sites even when one of the subunits does not bind the ligand in its homomeric form (**Fig. 5B**). Interestingly, we found clear differences between the interaction networks associated with the two heteromeric binding sites, thus providing structural evidence that heteromerization creates distinct pocket environments and thereby alters receptor-ligand recognition. The hydrophobic CRT1 binding pocket, important for binding molecules from prey, progeny, and mates^2,3,12^, contrasts with a substantially less hydrophobic region in CR918 that reshapes the heteromeric binding site (**Fig. 5C**). Replacing arginine at position 141 in the binding pocket of CR918 with corresponding hydrophobic tryptophan in CRT1 resulted in CRT1-918 heteromers with higher affinity for progesterone (**Fig. 5D**). In addition to this conserved hydrophobic region, the outer binding pocket is under positive selection and is important for ligand selectivity^2^. We found that replacing the polar residue arginine at position 210 in CR918 with the corresponding leucine residue from CRT1 reduced progesterone affinity compared to wild type receptors, likely by disrupting noncovalent interactions within the heteromeric pocket (**Fig. 5D, Extended Data Fig. 10A-D**). Thus, heteromerization results in structural rearrangement of the ligand binding pocket that impacts sensitivity to ecologically relevant ligands.

**Figure 5:**
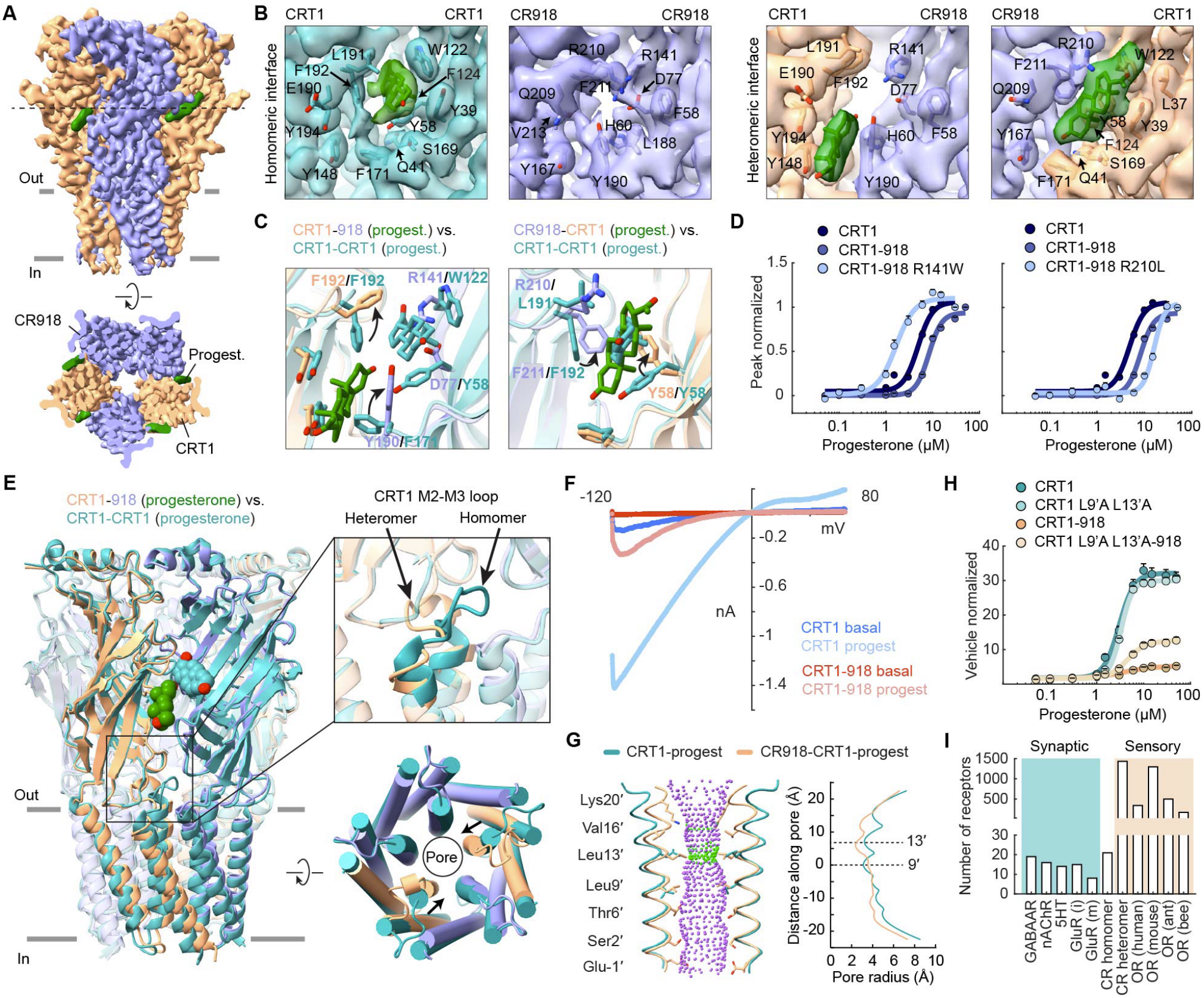
Heteromerization remodels the ligand binding pocket and ion channel pore to form distinct functional receptors. **(A)** Cryo-EM density map of the heteromeric receptor complex CRT1-918 at a 2:3 stoichiometry. This complex yielded the highest-resolution reconstruction among the particle-sorting classes. **(B)** Cryo-EM molecular maps of the homomeric interfaces in CRT1 from PDB 9YI4 (left) and CR918 (right) and heteromeric interfaces in CRT1-918 (left) and CR918-CRT1 (right). **(C)** Overlay of the atomic models of the heteromeric CRT1-918 (left) or CR918-CRT1 (right) receptors with the homomeric CRT1 receptor. Progesterone is shown in green. **(D)** Progesterone dose-response relationships for CRT1 homomer (EC50= 5 ± 0.4 µM) and CRT1-918 with CR918 R141W mutation (left, EC50= 2.1 ± 0.5 µM) and CR918 R210L mutation (right, EC50= 22 ± 4 µM). **(E)** Overlay of the cryo-EM molecular maps of the homomeric receptor complex CRT1 and heteromeric complex CRT1-918 bound to progesterone, highlighting the differences in conformational change of the M2-M3 loop in the homomeric versus heteromeric states (inset). **(F)** Representative current-voltage relationship from cells expressing CRT1 (blue trace, n= 10 cells, mean peak current 1.4 ± 0.3 nA) or CRT1-918 (red trace, n= 8 cells, mean peak current 0.4 ± 0.04 nA) during basal conditions and in response to 30 µM progesterone. The heteromeric receptor response to progesterone was significantly lower than the homomeric response (t-test, p= 0.02). **(G)** Overlay of the ion permeation pathway of the homomeric CRT1 and heteromeric CRT1 receptor (left). Spheres represent pore shape. Overlay of the pore radius as a function of the distance along the pore (right). **(H)** Progesterone dose-response relationships for CRT1 wild type and L9 ′ L13 ′ double mutants in homomeric and heteromeric complexes. Peak response amplitude (vehicle folds) for CRT1 31.8 ± 2, CRT1-918 5.1 ± 0.3, CRT1 L9 ′ L13 ′ mutant 29.2 ± 1, CRT1 L9 ′ L13 ′ −918 11.8 ± 0.9. n=32 replicates. **(I)** Comparison for the number of receptors genes expressed in the human nervous system (Synaptic) versus sensory receptors in human, octopus, mouse, ants and honeybees.

CRs transduce chemical information by directly coupling ligand binding to a conformational change that opens an ion conducting pathway for the permeation of cations. In Cys-loop receptors, ligand binding induces a conformational change in the extracellular domain (ECD) that is transmitted to transmembrane α-helices (TMD) through a coupling region that includes the M2-M3 loop, resulting in pore opening^29^. Interestingly, the M2-M3 loop adopts different conformations in homomeric and heteromeric CRT1 (**Fig. 5E**), suggesting that the ECD-TMD junction undergoes stoichiometry-dependent structural rearrangements that could affect ion transduction in CRs. Consistent with this finding, patch-clamp electrophysiology demonstrated that heteromeric CRT1-918 exhibited drastically reduced current amplitude compared with the CRT1 homomer (**Fig. 5F**). Structural analysis further revealed that the CRT1-918 assembly exhibited a narrower ion channel pore due to a constriction at the conserved Cys-loop pore residues L9′ and L13′ in the heteromeric but not homomeric complex (**Fig. 5G**). Substitutions of both pore leucine residues to the smaller amino acid alanine increased the current amplitude in CRT1-918 heteromers, but not in the CRT1 homomeric receptor (**Fig. 5H, Extended Data Fig. 10E**).

The heteromeric receptor CRT1-918 reveals profound remodeling of the ligand-binding pocket and ion permeation pathway that impacts ligand sensitivity and signal transduction relative to homomeric receptors. Representation of the physicochemical properties of complementary subunit binding sites across the CR tandem reveals high heterogeneity and suggests a broad ligand-binding space that can greatly influence chemosensory function (**Extended Data Fig. 10F**). These results indicate that the total functional diversity of CR complexes far exceeds the number of genes encoded in the octopus genome, paralleling other sensory receptor systems that achieve the same function through gene expansion^30^ (**Fig. 5I, Extended Data Fig. 10G, H**). Collectively, our results support a new strategy for encoding complex chemical environments, in which a single tandem gene array can generate structural and functional receptor diversity suited to extensive peripheral processing in the large, decentralized octopus nervous system.

## Discussion

A common strategy for sensing complex chemical environments is to distribute stimulus detection across populations of sensory cells, each expressing a single broadly tuned receptor. This organization has evolved independently in diverse organisms and is exemplified by olfaction, in which each sensory neuron expresses one receptor gene from a repertoire ranging from a few dozen genes in invertebrates to thousands in vertebrates^31^. The repeated evolution of this expression motif parallels the emergence of centralized nervous systems capable of integrating peripheral sensory information through conserved and efficient coding strategies^32^. In contrast, the CR expression pattern more closely resembles bitter taste receptor expression in mammals and insects^23,24^ and odorant receptors in mosquitos^33^. Octopuses exhibit a much larger combinatorial repertoire through gene duplication and structural diversification, suggesting a new strategy for encoding of chemical information suitable to animals with large decentralized nervous systems^34–37^.

The Cys-loop family of ion channels shares a common structural architecture. Most characterized heteromeric assemblies exhibit restricted subunit compositions and defined assembly rules. GABA_A_ receptors exhibit greater heterogeneity, with extensive subunit substitution, but generally follow an assembly rule of two pairs of alternating α and β subunits and a single γ subunit^38^. Mature skeletal muscle nicotinic acetylcholine receptors, the closest relatives of cephalopod CRs, contain four distinct subunit types but adopt a single subunit arrangement^20,39^. In contrast, although CRs retain the overall Cys-loop architecture, they assemble with significant promiscuity, with a single pair of subunits capable of forming every possible arrangement. This combinatorial assembly, coupled with transcriptional divergence from the ancestral gene family, generates a wide diversity of ligand-binding environments.

The repurposing of neurotransmitter related gene families for sensory functions has occurred independently in other lineages. For example, invertebrate ionotropic receptors (IR) derived from ancestral ionotropic glutamate receptors and are genetically required for environmental sensation in diverse sensory organs across invertebrates^40,41^. In this family of ion channels, coreceptor subunits contribute to assembly and stability, whereas tuning subunits provide structural features that impact ligand binding^42,43^. Consequently, the encoding capacity of the IR system does not emerge from heteromerization as for octopus CRs but rather arises from the diversity of tuning receptor genes, whereas coreceptor heteromerization enables the function of receptors rather than increasing the diversity of ligand binding.

Beyond sensory systems, heteromerization may also expand ligand-recognition diversity in other receptor systems. For example, the toll-like receptor gene family supports broad innate immune responses by recognizing pathogen-associated molecular patterns through receptor specific homo- or heterodimeric complexes^44,45^. The repeated emergence of heteromerization as a strategy for generating receptor diversity in decentralized chemical recognition systems highlights divergent strategies animals use to cope with complex environments and elaborate cellular responses.

## Acknowledgements

We thank C. Winkler for providing octopuses; B. Walsh for assistance with animal care; A. Grearson for photography and illustrations; T. Scott for help with evolutionary analyses; R. Losick, C. Dulac and W. Valencia-Montoya for comments on the manuscript; The Harvard Center for Biological Imaging (HCBI); The Bauer Core facility; The UC San Diego Cryo-EM Facility. A portion of this research was supported by NIH grant R24GM154185 and performed at the Pacific Northwest Center for cryo-EM (PNCC) with assistance from Omar Davulcu and Rose Marie Yasuda.

## Author contributions

Conceptualization: PSV and NWB; Methodology: PSV, HJ, RM, SM, HL, AS, REH and NWB; Investigation: PSV, HJ, RM, SM, HL, AS, REH and NWB; Visualization: PSV, HJ, RM, HL and AS; Funding acquisition: PSV, HJ, RM, AS, REH and NWB; Project administration: AS, REH and NWB; Supervision: AS, REH and NWB; Writing original draft: PSV and NWB; Review & editing: PSV, HJ, RM, SM, HL, AS, REH and NWB.

## Data availability

Single-nucleus ATAC-seq and strand-specific RNA-seq data generated in this study have been deposited in the Gene Expression Omnibus under accession numbers GSE354216 and GSE354286, respectively. Bulk tissue RNA-seq data are available at the Sequence Read Archive under BioProject PRJNA1336213. The atomic models and cryo-EM maps of CR918 homopentamer, the CRT1-CR918 heteropentamer, and the progesterone-bound CRT1-918 complex have been deposited in the Protein Data Bank (PDB) and Electron Microscopy Data Bank (EMDB) under the IDs PDB 40EP, 40EQ, and 40ER, and EMD-90034, EMD-90035, and EMD-90036, respectively. The extracellular domain (ECD) maps of different CRT1-918 assemblies have been deposited in the EMDB under accession codes EMD-90037 to EMD-90043.

## Materials and Methods

### Animals

California two-spot octopuses (*Octopus bimaculoides*) were wild caught along the coast of Southern California (Aquatic Research Consultants). Animals were kept in a system with recirculating natural sea water at 17 °C, pH 8, salinity of 32 ppt and fed daily with fiddler crabs (Northeast Brine Shrimp, Oak Hill, FL). For euthanasia, animals were anesthetized using a standardized sedation protocol with 3% ethanol in sea water followed by decapitation. All experiments were conducted following the guidelines of the institutional Animal Care and Use Committee of Harvard University.

### Museum samples

Specimens were collected in the wild on various dates and preserved in 70% ethanol by the Harvard Museum of Comparative Zoology (MCZ) (Vampyroteuthis infernalis, MCZ388325 and MCZ388321; Bathypolypus bairdii, MCZ380681; Octopus vulgaris, MCZ316922). Samples were imaged using an Axio Zoom V16 microscope equipped with a color camera (Zeiss).

### Cell culture

HEK293T cells (American Type Culture Collection) were grown in Dulbecco’s modified Eagle’s medium (DMEM, Corning), supplemented with 10% fetal bovine serum (PEAK Serum), 50 IU/mL penicillin and 50 µg/mL streptomycin (Gibco) at 37 °C and 5% CO_2_ using standard techniques. Cells were transfected in reduced serum media (Opti-MEM, Gibco) with Lipofectamine 2000 (Invitrogen) for 6 h at 37 °C and following the manufacturer protocol. 1 µg/mL of CR DNA and 0.5 µg/mL of GCaMP6s DNA were cotransfected for fluorescence plate reader-based experiments while 0.3 µg/mL of GFP was cotransfected for whole cell recordings. After transfection, Opti-MEM was aspirated and replaced by DMEM, and cells were let to express the plasmids for 48 h at 37°C. Before experiments, culture media was replaced by mammalian Ringer’s solution (see below). Plasmid DNA was amplified by transformation of Stellar competent cells (TaKaRa) and liquid culture followed by a Maxiprep purification (Zymo PURE).

### Agar cube behavior

Amino acids, bitter compounds, or ground crab were mixed into 1% molten agar. Agar cubes were presented to octopuses in their home tanks using a plastic rod. Trials were self-initiated, and the octopuses were allowed to interact freely with the stimuli. Behavioral trials were performed once daily over multiple days. A GoPro camera positioned laterally was used to record the behavioral sequences. Videos were manually inspected, and investigation time was classified according to whether the agar cubes were held by the arms or the beak.

### *Ex vivo* behavior

Severed arm tips from sedated animals were held by suction at the center of a chamber containing sea water. Chemicals were gently applied to arm tips at different concentrations and diluted in sea water. The arm autonomous movement was recorded from the top with a FLIR camera (Teledyne). Videos were down sampled, filtered with a gaussian blur, thresholded and binarized to extract the overall arm features (ImageJ, NIH). Overall arm movement was measured from generated kymographs across frames.

### Heterologous calcium assay

HEK293T cells were cultured in clear 96-well plates (Falcon) and cotransfected with CR genes and GCaMP6s as described above. Culture media was replaced with Ringer’s solution (see below), and cells were maintained at room temperature for at least 1 h to allow signal to stabilize at a low baseline. Fluorescence from transfected cells was recorded from the top using a BioTek Synergy Neo2 plate reader (Agilent). For dose-response experiments, compounds were prepared at 5x concentrations in a v-bottom 96-well plate (Greiner Bio-One) and applied after 3 min of baseline using a 96-channel pipette (MicroPro300, RAININ). For screening, either a custom compound set or the Tocris library (Tocriscreen 2.0) was diluted 3x from 10 mM DMSO stocks and added directly to cell-containing wells with a 96-channel pipette. Fluorescence in each well was monitored every 20 s during 20 min and responses were quantified as the peak calcium signal after compound addition, normalized to the response of the vehicle.

### Patch clamp electrophysiology

Intracellular recordings from CR transfected cells were performed using a MultiClamp 700B amplifier (Axon instruments). The signal was low-pass filtered at 3 kHz and sampled at 10 kHz with a Digidata 1550B interface (Axon Instruments). The amplifier was controlled through the pCLAMP software package (Axon Instruments). Cells were visualized using an inverted fluorescence microscope with DIC contrast (Olympus IX73). Whole-cell currents were recorded at a holding potential of –80 mV using pipettes filled with an internal solution of the following composition (in mM): 140 CsMeSO_4_, 5 NaCl, 1 MgCl_2_, 10 HEPES, 10 EGTA and 10 Sucrose. The pH of the internal solution was adjusted to 7.2 with CsOH and final osmolarity was 290 mOsm. Patch pipettes were obtained from thick-walled borosilicate glass capillaries (Sutter Instrument) using a horizontal puller (P-97, Sutter Instrument) and had resistances of 3-6 MΩ. A mammalian Ringer’s solution was used as extracellular solution and contained in mM: 140 NaCl, 5 KCl, 10 HEPES, 10 glucose, 2 CaCl_2_, 2 MgCl_2_. The pH of the ringer’s solution was adjusted to 7.2 with NaOH. Local perfusion of chemicals was performed using the SmartSquirt Micro-Perfusion system (Automate Scientific) and triggered by voltage steps delivered by the amplifier. Data were analyzed using custom software (MATLAB, MathWorks).

### Nerve recordings

Differential extracellular recordings were obtained from the exposed end of the axial nerve cord of severed arm tips using a bipolar suction electrode (A-M Systems) connected to an A-M Systems 1800 amplifier. Signals were band-pass filtered between 10 Hz and 10 kHz and digitized through a Digidata 1440A interface (Axon Instruments). Amplifier operation and data acquisition were controlled using the Clampex software (Molecular Devices). Chemicals were gently applied to arm tips at a final concentration of 100 µM in natural seawater. Data were analyzed using custom software (MATLAB, MathWorks).

### Bulk RNA sequencing

RNA sequencing data was obtained from the NCBI Sequence Read Archive under the BioProject accession number PRJNA1336213. *De novo* transcriptomes were generated from tissues of *O. bimaculoides*. Adapter and quality trimming was performed using Trim Galore and transcriptomes were assembled using Trinity. Candidate coding regions were identified using TransDecoder and transcript abundance quantified using Kallisto. Gene annotation was performed using Diamond. We used the *O. bimaculoides* CR coding sequences as queries for the search of homologue sequences across different species using JackHMMER with an e-value of 10e−10. Sequences were clustered at 100% identity using CD-Hit to collapse duplicates and aligned with MAFFT. Maximum likelihood trees were built using IQ-TREE and visualized in FigTree.

### Single-nucleus ATAC sequencing

For single-nucleus ATAC-sequencing (snATAC-seq) experiments, sucker sensory epithelium from non-mating and mating arms of an adult male *O. bimaculoides* was carefully dissected. Nuclei were isolated and libraries prepared with the Chromium Next GEM Single Cell Multiome ATAC+Gene Expression Reagent Bundle (10x Genomics, PN-1000285) according to the manufacturer’s protocol. Libraries were indexed with dual sample indices (SI-NA-H7 to SI-NA-H10), pooled isomolarly and sequenced on one lane of an Illumina NovaSeq X at 50/8/24/50 cycles (Read 1/i7/i5/Read 2). Reads were demultiplexed by sample index. A custom reference was built using the software Cell Ranger ATAC v2.2.0 from the *O. bimaculoides* genome assembly ASM119413v2 (NCBI GCF_001194135.2) and its NCBI annotation. Reads were aligned and fragment files generated with Cell Ranger. Fragment files from all libraries were analyzed together in ArchR v1.0.3^46^ in R v4.5.1, using a genome annotation forged from the reference FASTA and a gene annotation built from the NCBI GTF (29,137 annotated transcription start sites (TSS)). Nuclei with a TSS enrichment ≥ 1 and ≥ 500 unique fragments were retained, yielding 11,200 nuclei. The median number of unique fragments per nucleus was 4,922, and 78.4% of fragments were shorter than 147 bp. Dimensionality was reduced by iterative latent semantic indexing (LSI) on the genome-wide tile matrix. Nuclei were clustered by graph-based clustering at resolution 0.5, yielding 11 clusters (170 to 2,566 nuclei each), and visualized by Uniform Manifold Approximation and Projection (UMAP) computed on the LSI dimensions. Peaks were called for each library with MACS2^47^ through ArchR and merged into a reproducible peak set, from which a peak-by-nucleus matrix of Tn5 insertion counts was computed.

The CR tandem array was defined as NC_068995.1:37,740,370– 38,389,472 in chromosome 15. To compare CR accessibility across clusters, Tn5 insertions within each CR gene were summed per cluster, normalized to the total number of fragments in that cluster and z-scored across clusters. Promoters were defined as ±1 kb around the transcription start site of each gene. Promoter accessibility of CR genes (n = 20) was compared with that of nicotinic acetylcholine receptor genes (n = 29, identified from the NCBI annotation) and of 3,000 randomly selected protein-coding genes using two-sided Wilcoxon rank-sum tests with Bonferroni correction.

### Within-nucleus distribution of CR accessibility

Fragments overlapping promoters (TSS ± 1 kb) were assigned to genes. For nuclei with ≥ 2 fragments in promoters of a gene set (697 nuclei for the CR array), the number of distinct genes contributing fragments was compared with the number expected if fragments were distributed independently according to each gene’s share of fragments in the set. A spread index (0, all fragments from one gene; 1, independent) was calculated for the CR array (0.71) and for 1,000 random blocks of 20 neighboring genes on the same chromosome (span < 1.5 Mb; median 0.58, 95% range 0.49–0.70; empirical P= 0.019). Local background was estimated from 2-kb windows 5 kb up- and downstream of each TSS, and the CR value was compared with the 667 blocks of matched background (99th percentile).

### Phylogenetic analysis of CRs and nAChRs

Protein sequences of *O. bimaculoides* CRs (n = 21; longest open reading frame of each gene) and nAChRs (NCBI annotation; 23 full-length sequences ≥ 350 amino acids from 29 genes) were aligned with FAMSA, and alignment columns with > 50% gaps were removed. Pairwise distances were Kimura-corrected, and an unrooted tree was built by neighbor joining; node support was estimated from [N] bootstrap replicates (**Fig. 1I**).

### Promoter accessibility of CR and nAChR genes

Promoter accessibility per cluster was calculated by pooling promoter fragments (TSS ± 1 kb) of all genes in a family across the nuclei of each cluster, normalized to the total fragments of the cluster and to the number of genes, and expressed relative to the genome-average promoter (log_2_). Standard errors were estimated as the standard deviation of 2,000 bootstrap resamples of nuclei within each cluster (**Fig. 1M**). CR promoters were more accessible than nAChR promoters in 9 of 11 clusters (paired two-sided Wilcoxon signed-rank test across clusters, P = 0.018) and, across all nuclei, 1.5-fold more accessible (95% CI 1.43–1.59; bootstrap over nuclei). Promoter accessibility and sucker enrichment of CR (n = 20) and nAChR (n = 29) genes were compared with two-sided Mann–Whitney U tests, and the proportions of genes both accessible and sucker-enriched (both log_2_ > 0) with Fisher’s exact test. Pseudo-bulk accessibility across the CR array (Extended Data Fig. 2F) was computed from Tn5 insertions of all nuclei in 200-bp bins. Sucker enrichment of expression (Fig. 1E) was calculated as log_2_ of mean CPM in hectocotylus and sucker rim relative to lip, skin, olfactory organ, eye and brain.

### Selection analysis

CR and nicotinic acetylcholine receptor-like sequences were extracted from available cephalopod genomes. Codon-based alignments were generated using PAL2NAL^48^, HyPhy^49^, and MAFFT^50^. Sites under positive selection were identified with the Mixed Effects Model of Evolution (MEME) in HyPhy, applying the default significance cutoff of LRT= 4.3. Purifying selection was further assessed using the Fixed Effects Likelihood (FEL) method implemented in HyPhy.

### CR array organization and nomenclature

CR loci on the orthologous chromosomes or scaffolds of *O. vulgaris* (OX597828.1), *O. sinensis* (CM016874.1) and *H. maculosa* (JACXVO010028199.1) were identified by tBLASTn with *O. bimaculoides* CR proteins as queries. Overlapping hits were merged into single loci. Open reading frames were extracted from the genome sequence (*O. vulgaris, O. sinensis*) or from the tBLASTn alignments (*H. maculosa*). CR proteins were aligned with FAMSA and columns with >50% gaps were removed (393 positions). A neighbor-joining tree was built from Kimura protein distances and rooted with *O. bimaculoides* nAChR α3, α7 and β3 subunits (LOC106869052, LOC106882137, LOC106869618). Support was estimated from 500 bootstrap replicates. Subfamilies were defined as clades containing genes from all four species. Orthologs were defined by phylogenetic grouping and conserved position in the array; where closely related copies were not resolved by the tree, position was used. Amino-acid identity was calculated over shared ungapped positions of the trimmed alignment.

### Immunohistochemistry

Tissues were fixed overnight at 4 °C in 4% paraformaldehyde in PBS, then embedded in OCT and stored at –80 °C until use. Cryosections 20 µm thick (Leica CM3050S) were collected on Superfrost Plus slides (Thermo Fisher Scientific) and rinsed in PBS containing 0.1% Triton X-100 (PBST). Non-specific binding was blocked for 1 h at room temperature with 10% normal goat serum in PBST. Sections were then incubated overnight at 4 °C in 2.5% normal goat serum in PBST containing mouse anti-acetylated α-tubulin (1:1000, Millipore Sigma T6793). After 30 min washing in PBST, samples were incubated for 2 h with Alexa Fluor 555 conjugated goat anti-mouse secondary antibody (Thermo Fisher Scientific A-21422), followed by nuclear staining with 10 µM DAPI (Invitrogen). Slides were dried and mounted in ProLong Gold (Thermo Fisher Scientific). Control sections processed without primary antibody showed no labeling and were used to define background levels at the microscope. Imaging was performed on Zeiss LSM900 or LSM980 confocal microscopes, and images were analyzed with ImageJ (NIH).

### Immunocytochemistry

Transfected cells were allowed to express for at least 48 h at 37 °C and 5% CO_2_ and fixed with 4% paraformaldehyde in PBS for 1h at room temperature. Samples were blocked with 10% normal goat serum in PBST for 1h at room temperature and then incubated overnight at 4 °C with a solution of 2.5% normal goat serum in PBST and a mouse anti-HA-tag (1:300, Thermo Fisher Scientific 26183) or rabbit anti-FLAG-tag primary antibody (1:300, Cell Signaling #14793). The primary antibody was then washed for 30 min with PBST followed by incubation of the secondary antibody goat anti-mouse or goat anti-rabbit conjugated to the Alexa Fluor 555 dye during 2 h at room temperature. Nuclei were stained with DAPI and the coverslips dried and mounted in Prolong Gold (Thermo Fisher Scientific). Cells were imaged using a Zeiss LSM900 or LSM980 confocal microscope and images analyzed with custom software (MATLAB, MathWorks).

### Coimmunoprecipitation

HEK293T cells were cotransfected with CRT1 bearing a C-terminal 6xHis tag and a second CR gene bearing a C-terminal HA tag. Transfected cells were allowed to express for at least 48 h at 37 °C and 5% CO_2_, resuspended in PBS and pelleted by centrifugation for 5 min at 500 g. Cell pellets were resuspended in lysis buffer containing 100 mM sodium phosphate pH 8.0, 600 mM NaCl, 0.02% Tween-20, 1% (w/v) n-dodecyl β-D-maltoside (DDM, Anatrace) and EDTA-free protease inhibitor cocktail (Roche), and membranes were solubilized by end-over-end rotation for 1 h at 4°C. Lysates were clarified by centrifugation at 20000 g for 30 min at 4 °C, and 10% of the clarified supernatant was retained as input. Chelators, ionic detergents and reducing agents were excluded from all buffers contacting the resin. Cobalt-charged magnetic beads (Dynabeads His-Tag Isolation and Pulldown, Cat# 10103D, Invitrogen) were equilibrated in binding buffer and incubated with clarified CRT1-6xHis lysate for 5 min at 4 °C with rotation. Beads were collected on a magnet, washed four times with 300 µL binding buffer supplemented with 0.05% (w/v) DDM, and incubated with clarified partner lysate diluted in 6.5 mM sodium phosphate pH 7.4, 140 mM NaCl, 0.02% Tween-20 and 0.05% (w/v) DDM (700 µL final) for 30 min at 4 °C with rotation. Beads were washed four times as above and bound protein was eluted in 100 µL of 300 mM imidazole, 50 mM sodium phosphate pH 8.0, 300 mM NaCl, 0.01% Tween-20 for 5 min at 4°C. Input, flow-through and eluate fractions were combined 1:1 with 2X SDS sample buffer and incubated for 10 min at 37°C. Samples were resolved on 4–12% Bis-Tris gels, transferred to PVDF membrane, blocked for 1 h in 5% milk in TBST, and probed with mouse anti-HA (1:2500, Thermo Fisher Scientific 26183) to detect coprecipitated partners and with rabbit anti-6xHis (1:200) to confirm bait recovery. Blots were developed by enhanced chemiluminescence. Specificity was assessed in parallel on the same blot using beads incubated without CRT1-6xHis bait, and CRT1-6xHis beads incubated without partner lysate.

### *In situ* hybridization

Sucker cups were collected from deeply anesthetized animals, embedded in OCT and immediately frozen in dry ice. Samples were kept at –80 °C until used. Suckers were sectioned at a thickness of 20 µm using a cryostat (Leica, CM3050S) and mounted on Superfrost plus slides (Thermo Fisher Scientific). Fluorescent *in situ* hybridization was performed using the HiPlex RNAscope platform (Advanced Cell Diagnostics, ACD) and RNA probe sets were designed by ACD. The manufacturer’s recommended protocol was followed for probe hybridization and amplification in fresh frozen tissue. A total of 27 probes were hybridized in two sets of 12 probes and one set of 3 probes. Probes in each set were detected by three rounds of detection with the cleavable fluorophores Alexa Fluor 488, Dylight-550, Dylight-650 and Alexa Fluor 750. A set of 12 housekeeping genes was used as positive control, including RNA polymerase II subunit A (PolR2A), peptidylprolyl isomerase-B (Ppib), ubiquitin C (Ubc), hypoxanthine phosphoribosyltransferase-1 (Hprt1), actin-β (ActB), succinate dehydrogenase complex flavoprotein subunit A (Sdha), tubulin-β chain (TubB), lactate dehydrogenase (Ldha), glyceraldehyde-3-phosphate dehydrogenase (Gapdh), ribosomal protein L5 (Rpl5), tyrosine-3-monooxygenase (Ywhaz), ribosomal protein S15 (RpS15). Samples were imaged using a Zeiss LSM980 confocal microscope and images analyzed with custom ImageJ (NIH) and MATLAB software. Image stacks were registered using DAPI as reference.

### Receptor model

We described the opening of the channel by extending the Monod-Wyman-Changeux (MWC) model for heteromers. We used the binary limit, in which case a receptor is activated once the ligand concentration *c* exceeds the activation threshold 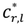. We showed that 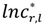 can be described by the geometric mean of the individual pockets’ open-state free energy interaction, which gives:

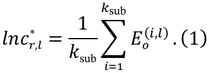

where *k*_sub_ is the number of subunits in the heteropentamer, and 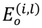 is the free energy difference between the bound and the unbound state of ligand *l* with the subunit *i*, when the channel is in the opened state. See **Supplementary Information S1** for the full derivation.

### Affinity kernel

We represented the chemical property of a ligand *l* and a pocket *i* as two vectors *v*_*l*_ and *v*_*i*_ in a morpho-chemical space. The interaction energy of a pocket *i* in the opened state, in presence of a ligand *l* rises with their distance *d*_*i*_ =∥ *v*_*i*_ – *v*_*l*_ ∥ as a saturating Gaussian radial basis function:

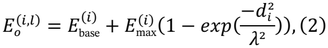

where 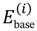 is the energy at a perfect match (*d*_*i*_ = 0), 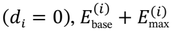 that at full mismatch (*d*_*i*_ → ∞), and λ the length scale of the morphochemical space (**Supplementary Information S2B). Fig. S2B** shows this *c*^*^(*d*) shape at the single-pocket level.

### Environment and simulation loop

The environment consisted of *L* ligands spread among *n*_families_ chemical families. For a given family *f* and a ligand ℓ, we assumed *v*_ℓ_ ~ *N*(*v*_*f*_, σ_shape_) (**Supplementary Information S2A**). A sniff is one random sensing event drawn from this pool. The number of ligands present, *S*, follows a zero-truncated Poisson restricted to the pool size,

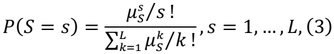

with rate µ_s_ the mean number of ligands per sniff and *S* ≥ 1 so no sniff is empty. Each ligand present, then takes a concentration *c*_ℓ_ ~ LogNormal(*log*µ_*c*,ℓ_, σ_*c*,ℓ_).

A single ligand activates receptor *r* once its concentration exceeds the threshold, 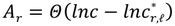. For a sniff, we combined the effect of several ligands into the receptor drive:

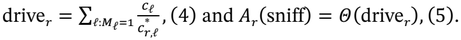

where the sum in (5) runs over all ligands ℓ present in the sniff, i.e., those for which *M*_ℓ_ = 1.

### Perfect-array regime

All results are in the regime where homomer arrays reach their information theoretic limit *H*(*A*) = *R*. In that regime, *H*(*A*) is insensitive to the precise parameters used, so any shortfall of a heteromer array reflects the array itself. This holds for *R* ≲ 2µ_*s*_, a morphochemical space of dimension *D* ∈ [5,15), average families distance *d*_fam_/λ ~ [0.5,1.5) and for the reduced spread 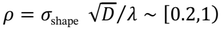. Justifications are in **Supplementary Information S3**.

### Entropy estimation

We bracketed *H*(*A*) with the Kolchinsky-Tracey lower and upper bounds (Kolchinsky and Tracey 2017), built from pairwise affinities between the *B* sniffs of a batch. With *A*_*i,r*_ defined in (Eq. (7)) for a sniff *i*, and *A*_*i*_ ≡ (*A*_*i*,1_, …, *A*_*i,R*_), the mean per-sniff conditional entropy is

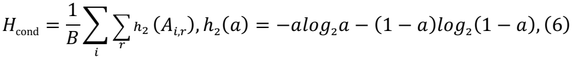

the two bounds read

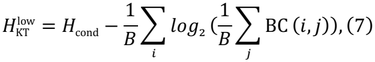

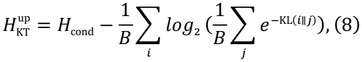

with BC the Bhattacharyya affinity and KL the Kullback-Leibler divergence computed in natural log between the product-Bernoulli components of a sniff. The derivation is in **Supplementary Information S4**.

### Gene pattern diversity

The nominal diversity of CR gene patterns within a sucker was extrapolated by inverting the power law fit for the histogram = *n* = *a ID*^−0.97^ (**Extended Data Fig. 10G**) where *ID* is the gene pattern ID and *n* is the number of cells expressing gene pattern *ID* in the sucker. Assuming *n* = 1 for *ID* = *ID*_*max*_, *n* = (*ID*/*ID*_*max*_)^−0.97^. The amplitude *a* is obtained by normalization: if a sucker contains *N* sensory cells, then 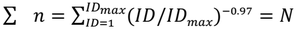, and inverting this equation numerically we find that the maximum number of patterns grows approximately linearly with the number of cells in the sucker (see **Extended Data Fig. 10H**). For *N* ranging from 5000 to 10000, *ID*_*max*_ = 770 to1430, used in Fig 5I (bar “CR heteromer”). The effective diversity of patterns is likely smaller than this nominal diversity, e.g. if the readout is to be combined across many cells expressing the same pattern.

### CRT1-918 expression and purification

The full-length CR918 gene with a C-terminal twin-strep tag and CRT1 gene with a C-terminal Rho1D4 tag were linked by a P2A self-cleaving peptide gene and subcloned into the pSBtet-GP vector. The pSBtet-GP vector was a gift from Eric Kowarz (Cat # 60495, Addgene)^51^. The Sleeping Beauty transposase system was used to generate a stable cell line for CRT1-918 heteromer expression. HEK293s GnTI^−^ cells (ATCC CRL-3022) were transfected with plasmid DNA (pSBtet-GP-CRT1-918 + pCMV(CAT)T7-SB100) and cultured in DMEM supplemented with 10% FBS at 37 °C and 8% CO_2_. The pCMV(CAT)T7-SB100 plasmid was a gift from Zsuzsanna Izsvak (Cat # 34879, Addgene)^52^. After 24 h, 1 µg mL^−1^ puromycin was added to select for cells stably expressing CRT1-918. Selection was maintained for 9 days and terminated once >90% of the cells exhibited green fluorescence. After confirming the expression of the target gene, cells were adapted to suspension culture in Freestyle293 media (Thermo) supplemented with 2% FBS and penicillin streptomycin (Gibco). They were grown to 6.4 L at a density of approximately 3.5–4.0×10^6^ cells per milliliter at 37 °C. Then, 1 µg mL^−1^ doxycycline and 1 mM sodium butyrate were added to induce the expression of target protein and cells were cultured at 30 °C. Cells were harvested 72 h after induction by centrifugation, resuspended in TBS (20 mM Tris, 150 mM NaCl, pH 7.4) containing 1 mM phenylmethanesulfonyl fluoride (Sigma-Aldrich), then lysed using an Avestin Emulsiflex. Lysed cells were centrifuged for 15 min at 10,000 g and the supernatant was collected and centrifuged again for 2 h at 186,000 g. The membrane pellet was stored at −80 °C until use.

The membrane pellet was thawed in TBS + 1 mM PMSF and mechanically homogenized by a Dounce homogenizer. The membrane was solubilized for 1 h at 4 °C in TBS buffer with 40 mM n-dodecyl β-D-maltoside (DDM, Anatrace). Solubilized membranes were centrifuged for 40 min at 186,000 g at 4 °C. The supernatant was collected and passed over Strep-Tactin affinity resin (2 mL) at 0.8 mL min^−1^. The resin was washed with TBS buffer containing 1 mM DDM, then eluted with elution buffer (20 mM Tris, 150 mM NaCl, pH 7.4) supplemented with 5 mM D-desthiobiotin (Sigma-Aldrich) and 1 mM DDM. Next, 500 µL of Rho1D4 resin (Cat # 33103, Cube Biotech) was added to the eluate, and the mixture was incubated for 2 h at 4 °C. The resin was then washed, collected, and incubated with 1 mL of 1 mM 1D4 peptide (Ca t# 16201, Cube biotech) in TBS (pH7.4) with 1mM DDM for elution overnight. The supernatant was collected and concentrated to 500 µL, then centrifuged at 40,000 rpm for 20 min to remove aggregates before size-exclusion chromatography (SEC). The resulting supernatant was separated by SEC using a Superose 6 Increase 10/300 GL column (Cytiva) equilibrated with TBS buffer (pH 7.4) containing 1 mM DDM. SEC fractions corresponding to CRT1–918 were pooled and concentrated. The quality of the final sample was assessed by tryptophan fluorescence SEC and SDS-PAGE before cryo-EM grid preparation.

### Nanodisc reconstitution

To avoid potential agonist effects of DDM on CRT1 and achieve higher ligand occupancy, nanodisc reconstitution of the progesterone-bound CRT1-918 complex was performed after Strep-tag affinity purification. The plasmid for saposin A expression was obtained from Salipro Biotech AB^53^. Reconstitution was performed by modifying an established protocol^54^. Saposin A and soy polar lipids were mixed and nutated at 4 °C for 1 h. The protein and 0.2 mM progesterone in 0.2% DMSO were then added, and the mixture was nutated for another 30 min at 4 °C. The molar ratio of protein, saposin A, and lipids was 1:50:250. To remove the detergent, 100 mg of Bio-Beads were added, and the mixture was incubated at 4 °C overnight. An additional 100 mg of Bio-Beads were added the following day, and the mixture was incubated for another 2 h. The supernatant was collected and subjected to Rho1D4-tag affinity purification followed by SEC with buffer containing 0.2mM progesterone. The quality of the final sample was assessed by tryptophan fluorescence SEC and SDS-PAGE before cryo-EM grid preparation.

### Cryo-EM sample preparation

For both CRT1-918 in DDM and CRT1-918-progesterone in nanodiscs, a total of 3 µL of concentrated sample were applied to copper R1.2/1.3 300 mesh holey carbon grids (Quantifoil) that were glow-discharged at 30 mA for 80 s. The grids were immediately blotted for 2.5 s under 100% humidity at 4 °C and then plunge-frozen into liquid ethane cooled by liquid nitrogen using a Vitrobot Mark IV (Thermo Fisher Scientific).

### Cryo-EM data collection and processing

After screening grids in the UCSD Cryo-EM facility, grids were sent to the Pacific Northwest Center for Cryo-EM (PNCC) for large dataset collection. For CRT1-918 in DDM, a total 5,512 dose-fractioned images were collected on the 300 kV Titan Krios 4 (Thermo Fisher) using a BioContinuum K3 electron direct detector with BioContinuum HD energy filter. The total exposure was 50 e^−^/Å^2^ and the defocus range was set to −0.8 µm to −2.0 µm with a magnification of 105,000×, corresponding to a super-resolution pixel size of 0.415 Å and a physical pixel size of 0.827 Å/pixel after binning by 2. For CRT1-918-progesterone in nanodiscs, a total 27,147 dose-fractioned images were collected on the 300 kV Titan Krios 2 (Thermo Fisher) using a Falcon 4i direct electron detector with Selectris X energy filter. The total exposure was 50 e^−^/Å^2^ and the defocus range was set to −0.8 µm to −1.8 µm with a magnification of 130,000× and 0.9272 Å per pixel.

All data processing was performed using CryoSPARC v.4.7^55^. Dose-fractionated images were gain-normalized, and motion corrected in a CryoSPARC live session with default settings, except that F-crop factor in motion correction was set to 0.5 for the CRT1-918 dataset. The contrast transfer function was calculated through patch CTF. Particles were picked by template picker with a diameter of 200 Å and extracted with a 350-pixel box size for CRT1-918 and 256-pixel box size for CRT1-918-progesterone. The extracted particles were then down sampled by 2-fold. After several rounds of two-dimensional (2D) classification, ab-initio and heterogeneous refinement were used to filter the junk particles. Selected particles were re-extracted with full size and subjected to non-uniform (NU) refinement to generate the initial 3D volume with C1 symmetry^56^.

For the CRT1-918 dataset, to separate different assemblies, symmetry expansion was performed using the consensus map with C5 symmetry, followed by a local refinement of the ECD for each subclass. To determine the composition of each subunit, two focused maps encompassing the three glycosylation sites were generated: one showing glycan density for CRT1 subunit and the other lacking it (representing the CR918 subunit), together with a corresponding focused mask. Subsequently, the maps were used as input volumes for focused 3D classification with the input model, using a filter resolution of 4 Å and enabling hard classification. After 3D classification of particles corresponding to all five subunits, particles assigned to the CRT1 and CR918 subunits were separated. To undo symmetry expansion and assign particles to distinct assemblies, the “Remove Duplicate Particles” job was then performed.

Based on the well-resolved glycosylation densities in the ECDs, seven distinct assemblies were identified, excluding CRT1 homomer due to its low particle number. However, the CRT1 homomer had already been observed in our previous studies. To our surprise, the CR918 homomer was observed despite the use of two different affinity tags for sample purification. We hypothesize that the initial strep-tag affinity purification enriched receptors containing the CR918 subunit, resulting in the accumulation of CR918 homomers, which carry the highest number of strep-tags per assembly. This enrichment may have contributed to the contamination of CR918 homomers in the subsequent purification steps.

To minimize errors during 3D classification, two additional parallel 3D classification jobs were performed to validate the presence of these assemblies. Among the resulting classes, the maps corresponding to CR918 homomer and the 4:1 918-CRT1 heteromer exhibited better resolution than the others and were therefore selected for further refinement. For the CR918 homomer, intersecting particles from three separate 3D classification groups were selected, and a map was reconstructed from 26,588 particles at 3.6 Å resolution using non-uniform refinement with C5 symmetry. For the 4:1 918-CRT1 heteromer, intersecting particles from three 3D classification groups were collected, followed by local refinement. A 3D classification with a mask focused on the CRT1 subunit was performed, and the class displaying well-resolved glycosylation features of CRT1 was selected. The final map, reconstructed from 32,873 particles, achieved a resolution of 4.2 Å using local refinement. However, the TMD density remains poorly resolved in both maps, allowing only the backbone to be fitted into the density without clearly resolved side chains. Therefore, these maps were not suitable for pore diameter analysis. In addition, because DDM acts as an agonist of the CRT1 homomer and 3D classification cannot completely separate the different subunits, some contamination may remain, suggesting that the weak density in CR918 homomer pocket could be due to DDM contamination.

For CRT1-918-progesterone in nanodiscs, symmetry expansion using the consensus map was performed with C5 symmetry, followed by local refinement using the combined particles from all five subclasses. Then, particle subtraction was performed to generate the particles with only a single ECD subunit-subunit interface, followed by focused 3D classification with 8 classes. Based on the ligand density in the binding pocket and the glycosylation density, three classes clearly showed the CR918-918, CRT1-918, and 918-CRT1 interfaces. The remaining five classes appeared to contain mixtures of the CRT1-CRT1, CR918-918, CRT1-918, and 918-CRT1 interfaces. To simplify the subsequent analysis, the three well-resolved classes were selected to reconstruct the 918-918-CRT1-918-CRT1 assembly by undoing symmetry expansion. The final map was reconstructed from 23,536 particles at 3.3 Å resolution using local refinement (**Supplementary Information Table 2**).

### Model building, refinement and validation

The structure of the CR918 subunit was predicted using AlphaFold3^26^, and the CRT1 subunit model was obtained from PDB entry 8EIS^12^. Each subunit model was individually fitted into the cryo-EM density based on the characteristic features of the corresponding density using UCSF ChimeraX (v.1.7.1)^57^. The fitted subunits were then combined to generate the initial heteromeric model, which was subsequently subjected to several rounds of manual building in Coot (v.0.9.8.93) and global real space refinement in Phenix (v.1.20.1) using secondary structure restraints and Ramachandran restraints^58,59^. Model geometry and clash scores were checked by Molprobity^60^. The ligand restraint files were generated using the Grade Web Server (https://grade.globalphasing.org/) with default settings. Figures of protein structures and density maps were generated using UCSF ChimeraX and PyMOL (v.2.5.5, Schrodinger, LLC). The pore radius profiles were calculated by HOLE v.2^61^.

### Quantification and statistical analysis

All datasets were processed and graphed using custom scripts in MATLAB (MathWorks) or RStudio (Posit Software, PBC). Values are reported as mean ± SEM, with n indicating the number of independent experiments. Statistical significance was defined as p < 0.05, assessed with a nonparametric one-way ANOVA (Kruskal–Wallis test), unless otherwise stated. For all *in vivo* and *ex vivo* behavioral assays, data from multiple trials across at least three animals were pooled.

## Extended Data

**Extended data Figure 1.**
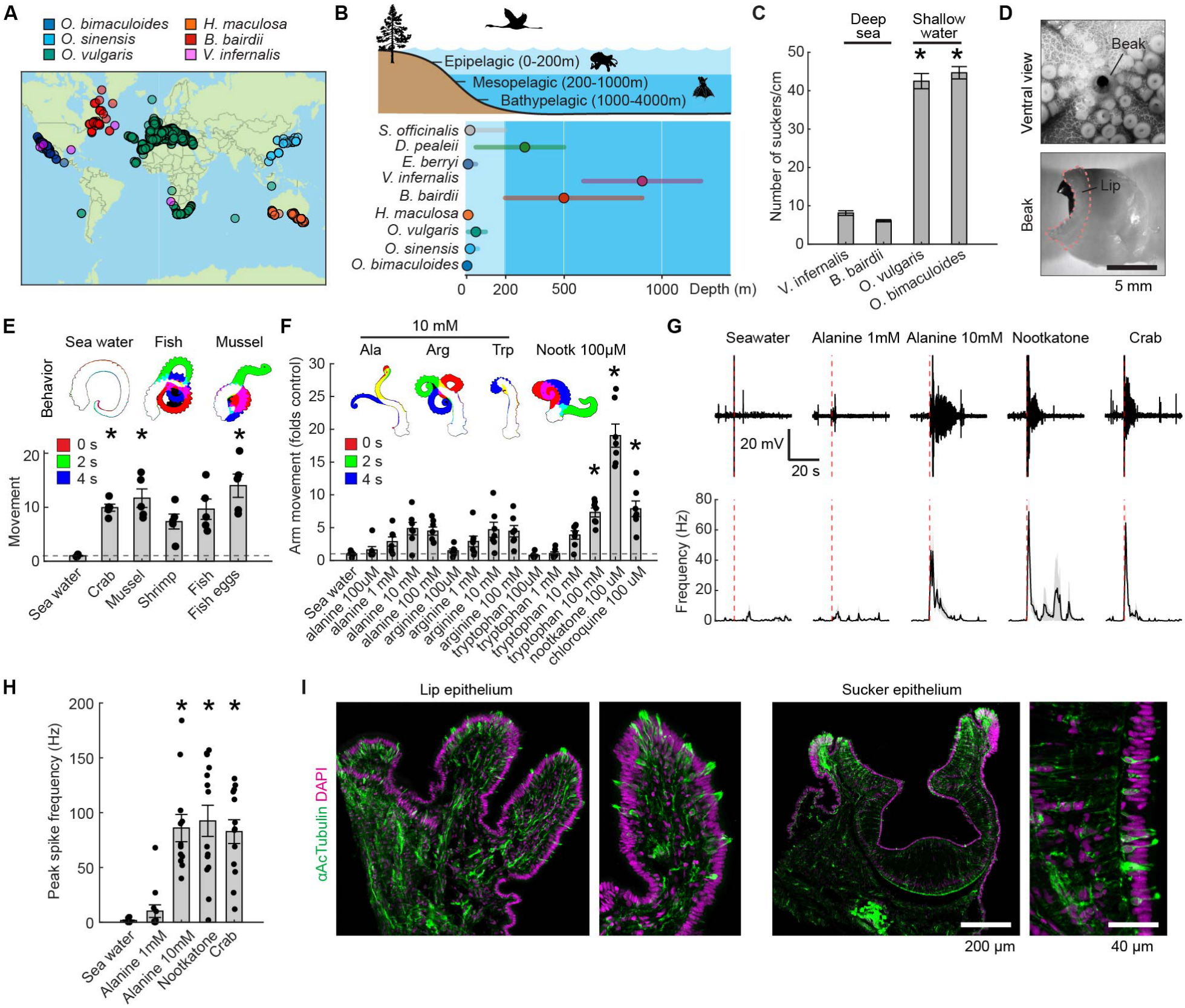
Octopus habitats and genomic organization of CRs. **(A)** Geographic distribution of octopus species represented in circles corresponding to distinct species. Data from iNaturalist. **(B)** Graph showing habitat depths for all analyzed cephalopod species. Light blue represents epipelagic zones, whereas dark blue represents mesopelagic and bathypelagic zones. Data from iNaturalist. **(C)** Quantification of the density of sucker cups from the arm tip of indicated species (n= 8 arms, 2 specimens per species). Asterisks indicate a significant difference (p<0.001) based on a Kruskal-Wallis test followed by Dunnett multiple comparison. **(D)** Ventral image of the beak in *O. bimaculoides* before (*top*) and after (*bottom*) dissection from the animal. The tissue around the beak opening (lip) is indicated by a red dashed line. **(E)** *Top*, kymographs of *ex vivo* octopus arm responses to fish and mussel extracts compared to sea water. Color indicates time during stimulus application. *Bottom*, bar graph with mean behavioral response to food extract normalized to the sea water response. Asterisks indicate a significant difference between the sea water response and food extracts (p< 0.001, Kruskal-Wallis test followed by Dunnett multiple comparison). **(F)** Average octopus arm responses to the amino acids alanine, arginine and tryptophan at increasing concentrations, and the bitter molecule nootkatone. Colored kymographs show representative movement in response to chemicals. n= 8 arms. Asterisks indicate a significant difference between the sea water response and amino acid or bitter molecule response (p< 0.001, Kruskal-Wallis test followed by Dunnett multiple comparison). **(G)** *Top*, axial nerve recordings from severed octopus arms in response to amino acids, bitter compounds and crab extract. *Bottom*, Plot with spike frequency during stimuli application. n= 3 arms, 12-16 trials. **(H)** Mean peak spike frequency measured in severed arm tips in response to amino acids, nootkatone and crab extract. n= 3 arms, 12-16 trials. Asterisks indicate a significant difference between the sea water response and the response to alanine, nootkatone or crab extract (p< 0.001, Kruskal-Wallis test followed by Dunnett multiple comparison). **(I)** Immunohistochemical staining of octopus “lip,” an epithelium that surrounds the beak (*top*), or sucker (*bottom*) sections using the neuronal marker α-acetylated tubulin (αAcTubulin).

**Extended data Figure 2.**
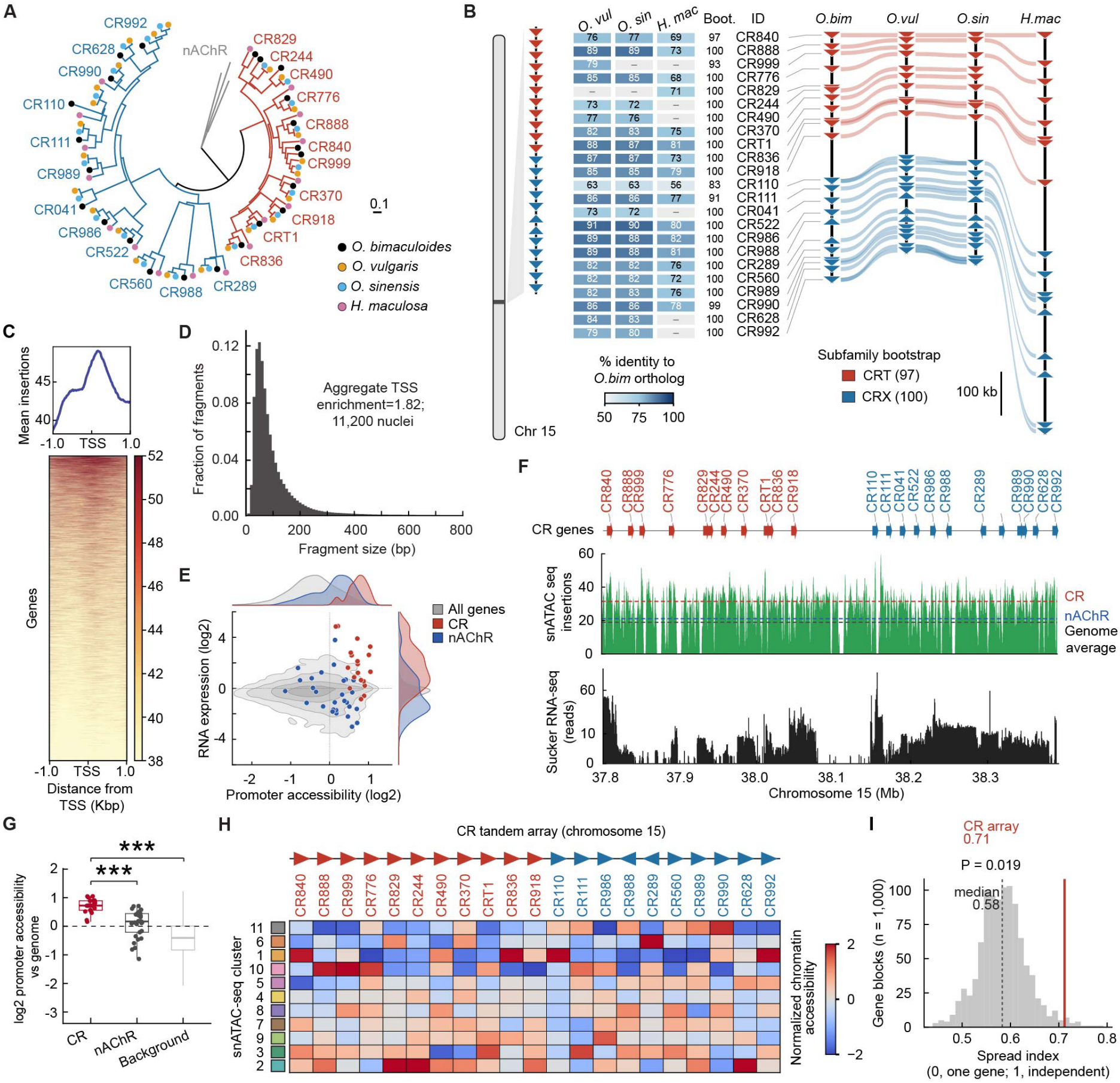
Organization and chromatin accessibility of the CR tandem array. **(A)** Phylogenetic tree of CR genes from the octopus species *O. bimaculoides, O. vulgaris, O. sinensis* and *H. maculosa*. Neighbor-joining tree of CR proteins, rooted with *O. bimaculoides* nicotinic acetylcholine receptor (nAChR) α3, α7 and β3 subunits. Branches correspond to the two CR subfamilies CRT (red) and CRX (blue) and dots indicate species. Only *O. bimaculoides* genes are labeled. Scale bar, 0.1 substitutions per site. **(B)** *Left, O. bimaculoides* chromosome 15 and the CR tandem array, with genes shown in array order and triangles indicating transcriptional orientation. *Right*, percentage amino acid identity of the *O. vulgaris, O. sinensis* and *H. maculosa* orthologs to the *O. bimaculoides* gene, bootstrap support value for each orthogroup and gene identifier. *Right*, conserved organization of the CR tandem array across octopods. CR arrays of *O. bimaculoides, O. vulgaris, O. sinensis* and *H. maculosa* are drawn to scale; triangles indicate transcriptional orientation, and ribbons connect orthologs, defined by phylogeny and conserved position. Colors indicate subfamily, with subfamily bootstrap support in the key. **(C)** Aggregate chromatin accessibility around annotated transcription start sites (TSSs; ±1 kb) (top), and heatmap of snATAC-seq signal at each TSS (bottom; rows are TSSs, sorted by signal). n= 29,137 annotated TSSs across 11,200 nuclei passing quality control. The color bar shows normalized Tn5 insertion density. **(D)** Fragment size distribution of the snATAC-seq dataset, used for quality control. 78.4% of fragments were shorter than 147 bp. Aggregate TSS enrichment, 1.82; per-nucleus median, 1.31. Median 4,922 unique fragments per nucleus. n= 11,200 nuclei. **(E)** Promoter accessibility (snATAC-seq, aggregate of 11,200 nuclei; log_2_ relative to the genome average) versus sucker enrichment of expression (log_2_ RNA, sucker-bearing tissues relative to other tissues) for all genes (grey contours), nAChR (blue, n = 29) and CR (red, n = 20) genes. CR versus nAChR: accessibility P = 1.2 × 10^−6^, sucker enrichment P = 4.9 × 10^−5^ (two-sided Mann–Whitney U test); accessible and sucker-enriched, 17/20 CR versus 5/29 nAChR (P = 4.6 × 10^−6^, Fisher’s exact test). **(F)** The CR array (chromosome 15: 37.80-38.39 Mb). CR gene models colored by subfamily (arrows, orientation); aggregate snATAC-seq signal (Tn5 insertions per 200 bp, 1-kb running mean; gaps, regions without mappable reads); dashed lines, mean promoter accessibility (TSS ± 1 kb) of CR (red) and nAChR (blue) genes and the genome average (black); and strand-specific RNA-seq read depth from sucker epithelium (both strands, 500-bp bins). Accessibility is elevated across the array rather than restricted to promoters. **(G)** Promoter accessibility of CR genes (n= 20), nicotinic acetylcholine receptor genes (nAChRs, n= 29) and randomly selected protein-coding genes (background, n=3,000), relative to the genome-wide average. Asterisks indicate significant differences (p< 0.001, two-sided Wilcoxon rank-sum test with Bonferroni correction). **(H)** Chromatin accessibility of individual CR genes (columns; array position and orientation shown above) in each snATAC-seq cluster (rows). Tn5 insertions within each CR gene were summed per cluster, normalized to total fragments in that cluster and z-scored across clusters. n= 11,200 nuclei. **(I)** Spread of promoter accessibility across CR genes within individual nuclei (697 nuclei with ≥ 2 CR promoter fragments). Spread index of the CR array (red) compared with 1,000 random blocks of 20 neighboring genes on the same chromosome (grey; dashed line, median). Empirical P= 0.019.

**Extended data Figure 3.**
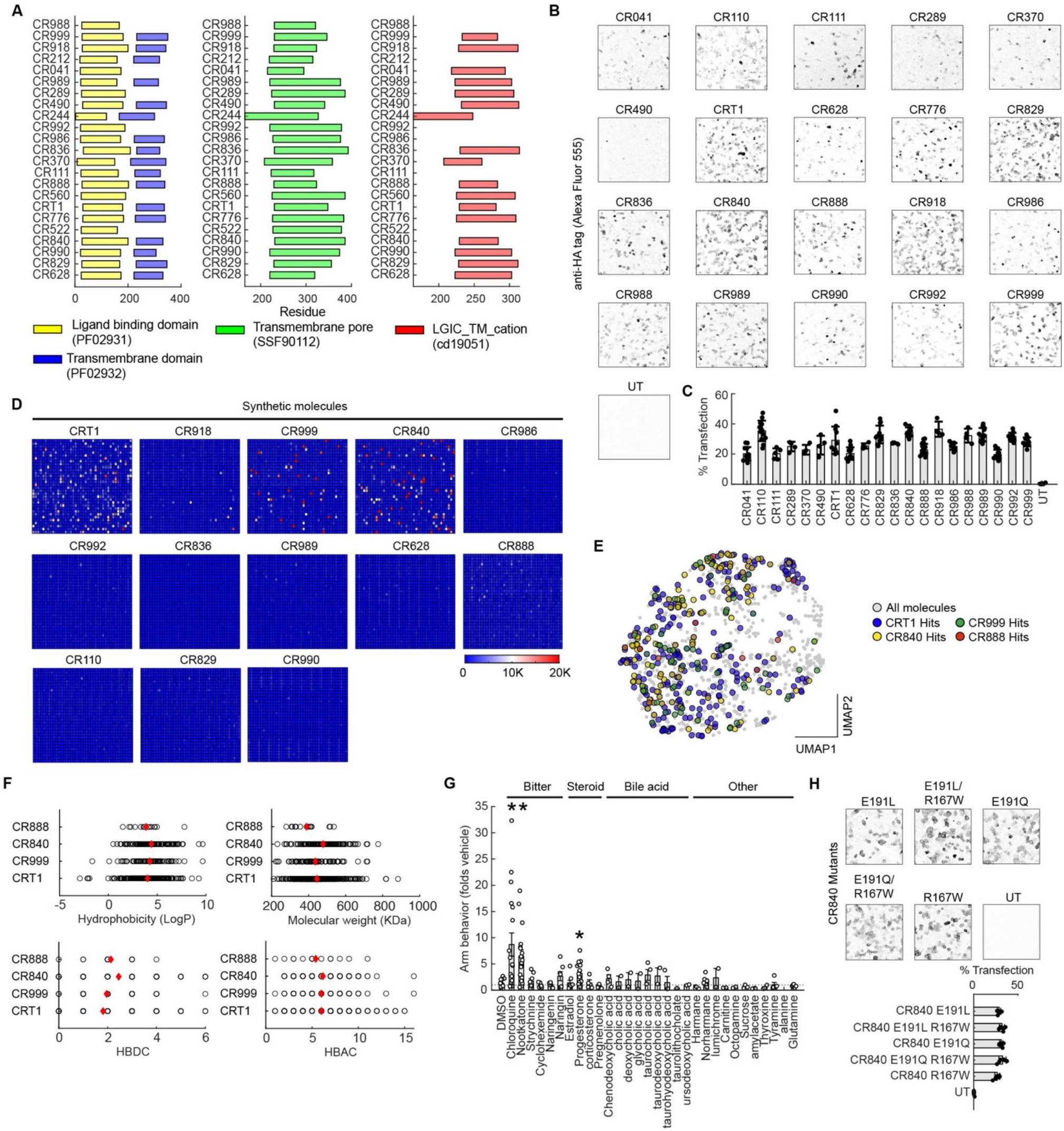
Heterologous expression of CRs, ion channels domain architecture, and physiology. **(A)** Protein domain prediction in octopus CRs using protein family (Pfam: PF02931, PF02932), Superfamily (SSF: SSF90112) and conserved domain (CDD: cd19051) databases. **(B)** Representative images of hemagglutinin (HA)-tagged CRs labeled using an anti-HA-tag antibody to validate protein expression. Immunostaining was absent in untransfected cells. **(C)** Transfection rates were estimated as the percentage of immunostained cells over the total number of DAPI cells. Each dot represents mean transfection percentage in a single image. n= 8 replicates per condition. **(D)** Octopus CRs were expressed in HEK293 cells together with the calcium sensor GCaMP6s to monitor receptor activity. GCaMP responses in HEK293 cells expressing a given CR (top label) in response to a panel of 1250 synthetic molecules (Tocriscreen). Each cell represents the maximal fluorescence after the addition of a single compound at a 10 µM final concentration. Scale bar represents peak response in arbitrary units. **(E)** 2-D visualization of UMAP analysis from 12 physicochemical properties of a panel of synthetic molecules. CRT1 hits are shown in blue, CR840 hits in yellow, CR999 hits in green and CR888 hits in red. Molecules in the panel are shown in grey. **(F)** Distribution of physicochemical properties of the molecules that elicited significant responses in CR888, CR840, CR999 and CRT1. Mean is indicated by a red marker. n= 1250 molecules, single replicate. **(G)** Octopus arm behavior in response to bitter, steroid, bile acids and other molecules. Responses represented as fold change over vehicle (DMSO). Asterisks indicate a significant difference between the vehicle response and the test molecule response (p< 0.001, Kruskal-Wallis test followed by Dunnett multiple comparison). **(H)** Wild type CR840 and mutants were tagged with HA and their expression in HEK293 cells was verified using immunocytochemistry.

**Extended data Fig. 4.**
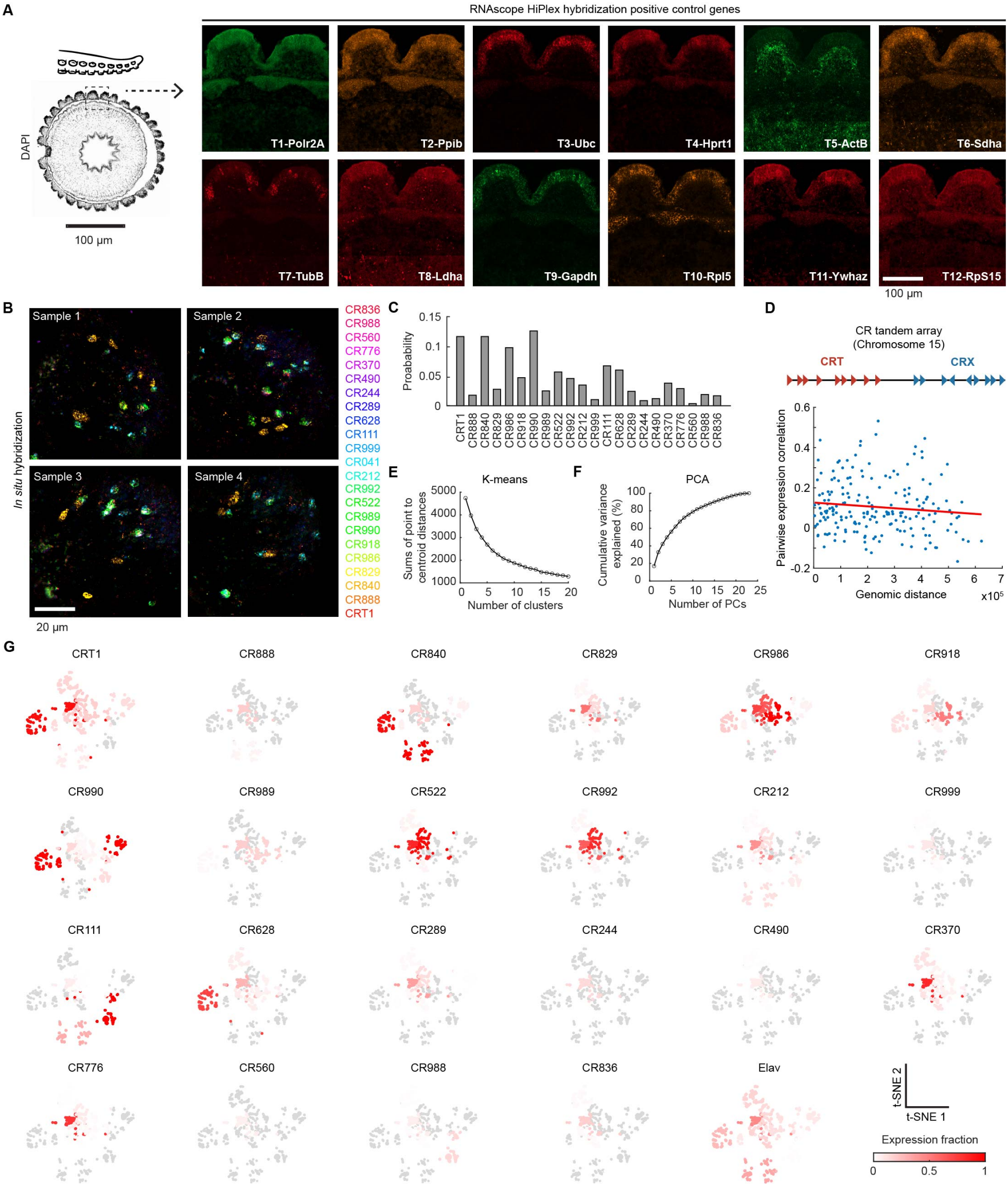
Spatial transcriptomics in octopus sucker cups. **(A)** *Left*, octopus sucker cup stained with DAPI. *Right*, expression of housekeeping genes was used as positive control across RNAscope HiPlex iterations. List of control genes included RNA polymerase II subunit A (PolR2A), peptidylprolyl isomerase-B (Ppib), ubiquitin C (Ubc), hypoxanthine phosphoribosyltransferase-1 (Hprt1), actin-β (ActB), succinate dehydrogenase complex flavoprotein subunit A (Sdha), tubulin-β chain (TubB), lactate dehydrogenase (Ldha), glyceraldehyde-3-phosphate dehydrogenase (Gapdh), ribosomal protein L5 (Rpl5), tyrosine-3-monooxygenase (Ywhaz) and ribosomal protein S15 (RpS15). n= 6 experiments. **(B)** Representative overlay of a multi *in situ* hybridization experiment for 24 *O. bimaculoides* CR genes. Color assignments are shown on the right. **(C)** Expression probability values per CR gene obtained from the RNAscope HiPlex *in situ* analysis. n= 6 experiments. **(D)** *Top*, CR tandem array organization. *Bottom*, pairwise expression correlation for all CR genes plotted against genomic distance for each gene pair. The red line shows a linear fit. Pearson’s correlation coefficient was *r* = −0.11 (p = 0.03). **(E)** Elbow plot used to select the number of clusters for clustering CR-expressing cells. n= 2545 cells. **(F)** Cumulative percentage of variance explained as a function of the number of principal components (PCs), computed from clustering analysis of cells expressing different CR genes. n= 2545 cells. **(G)** 2-D visualization of PC analysis of CR *in situ* data colored by gene. Color bar indicates fraction of cells expressing a given gene. n= 2545 cells.

**Extended data Figure 5.**
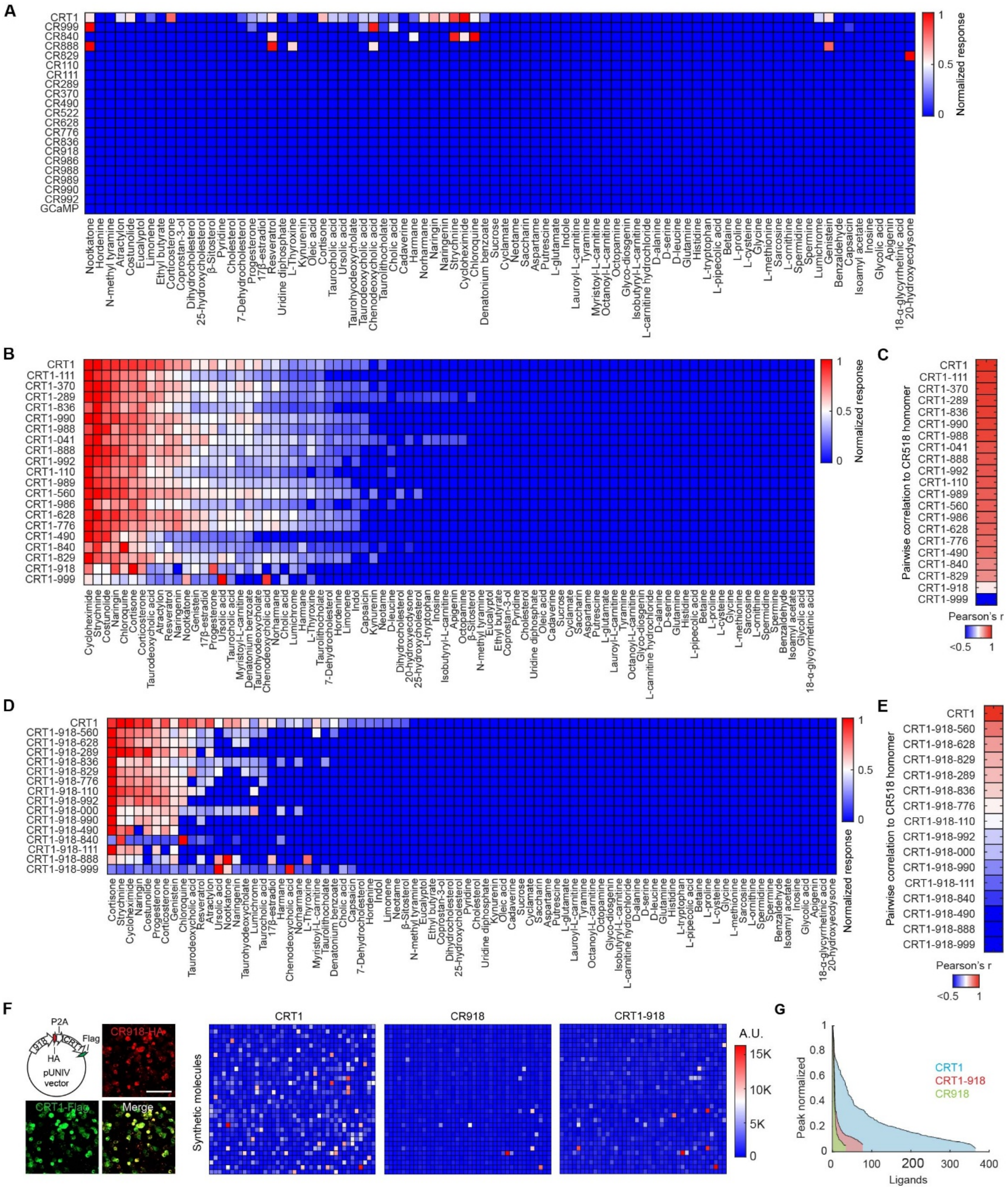
Molecular tuning of CRs and physical model of receptors. **(A)** Activity measurements from HEK293 cells expressing single CR genes in response to a panel of 80 molecules at a concentration of 100 µM. Responses were quantified by the increase in fluorescence of GCaMP6-expressing cells as an indicator of CR activity over basal (DMSO). Color bar shows normalized response amplitude by receptor. n= 3-6 replicates. **(B)** Activity measurements from HEK293 cells cotransfected with CRT1 and a second CR gene. n= 3-6 replicates. **(C)** Pearson’s r correlation coefficient for all receptor pairs tested in panel B compared to homomer CRT1. **(D)** Activity measurements from HEK293 cells cotransfected with the CRT1-918 construct and a third CR gene. n= 3-8 replicates. **(E)** Pearson’s r correlation coefficient for all receptor pairs tested in D compared to homomer CRT1. **(F)** *Left*, immunocytochemistry of cultured cells cotransfected with a plasmid containing CRT1 and CR918. *Right*, activity measurements in cells expressing CRT1, CR918 or CRT1-918 in response to a panel of synthetic molecules. Each cell in the heatmap represents the maximal amplitude response to a single molecule. Color bar indicates fluorescence in arbitrary units. **(G)** Overlap of response tuning curves for cells transfected with CRT1, CR918 or CRT1-918.

**Extended data Figure 6.**
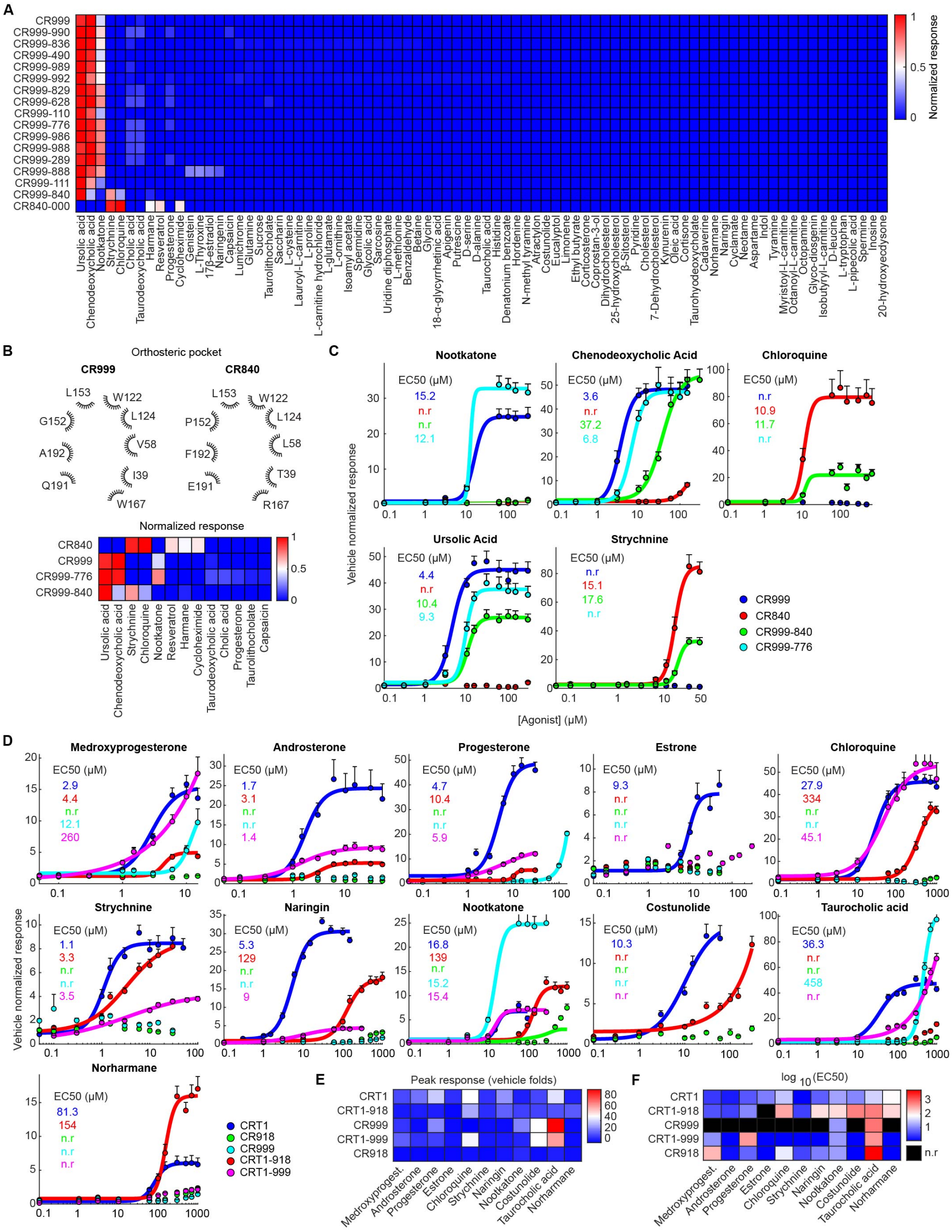
Selectivity and sensitivity of singular and coexpressed CRs. **(A)** Activity measurements from HEK293 cells cotransfected with CR999 and a second CR gene. Color bar shows normalized response amplitude. n= 3-6 replicates. **(B)** *Top*, diagram of the binding pocket residues obtained by alignment to CRT1 for CR999 and CR840 homomers. *Bottom*, activity measurements of hit molecules for the receptors on the left. **(C)** Dose-response relationships for terpene (nootkatone), bile acid (chenodeoxycholic acid and Ursolic acid), and bitter (chloroquine and strychnine) ligands for CR999 and CR840 homomers and CR999-840 and CR999-776 heteromer receptors. n= 8-32 experiments. **(D)** Dose-response activity relationships for steroids, bitter molecules, terpenes and bile acids for the homomer CRT1 (blue), CR918 (green), CR999 (cyan), CRT1-918 (red) and CRT1-999 heteromer (purple) receptors. n= 8-31 replicates. **(E)** Heatmap with peak responses normalized to vehicle for the receptors on the left. **(F)** Heatmap with ligand sensitivity values (EC50) of hits molecules for the receptors on the left. Black cells indicate no response (n. r).

**Extended data Figure 7.**
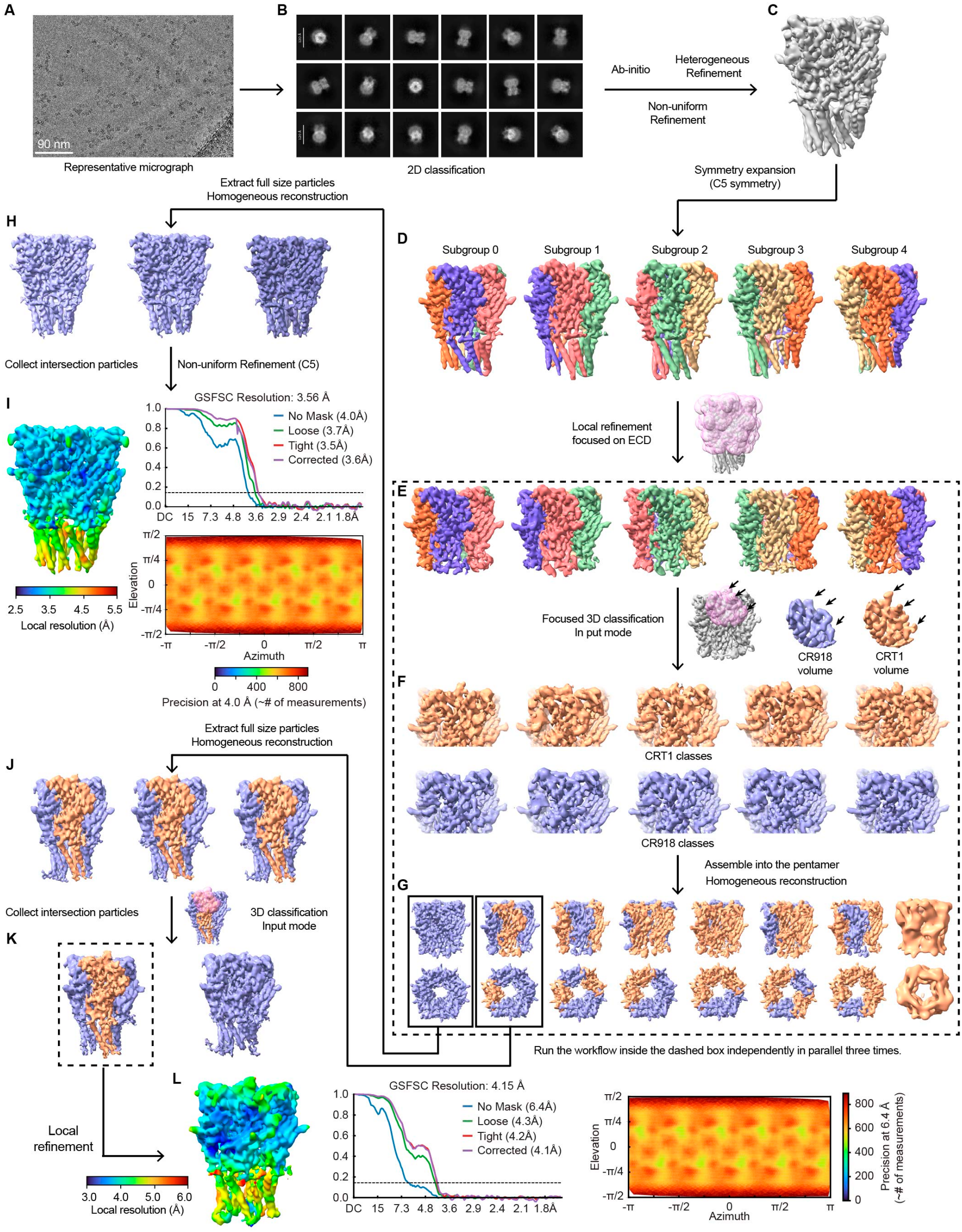
Data processing for CRT1-918 in DDM. **(A)** Representative cryo-electron micrographs from CRT1-918 dataset. **(B)** Representative 2D classes from the final selected 2D classes of CRT1-918 heteromer. **(C-G)** Workflow of symmetry expansion and 3D classification to identify individual CRT1 (wheat) and CR918 (light blue) subunits, and ECD maps with the assigned subunits in different assemblies. **(H-L)** Polishing of CR918 homomer maps (H-I) and 4:1 CR918-CRT1 maps (J-L) based on the 3D classification results. The final unsharpened maps (threshold level of 0.09) are colored according to local resolution. The Fourier shell correlation (FSC) plot indicates the resolution at FSC = 0.143, and the angular distribution plot shows particle orientation preferences.

**Extended data Figure 8.**
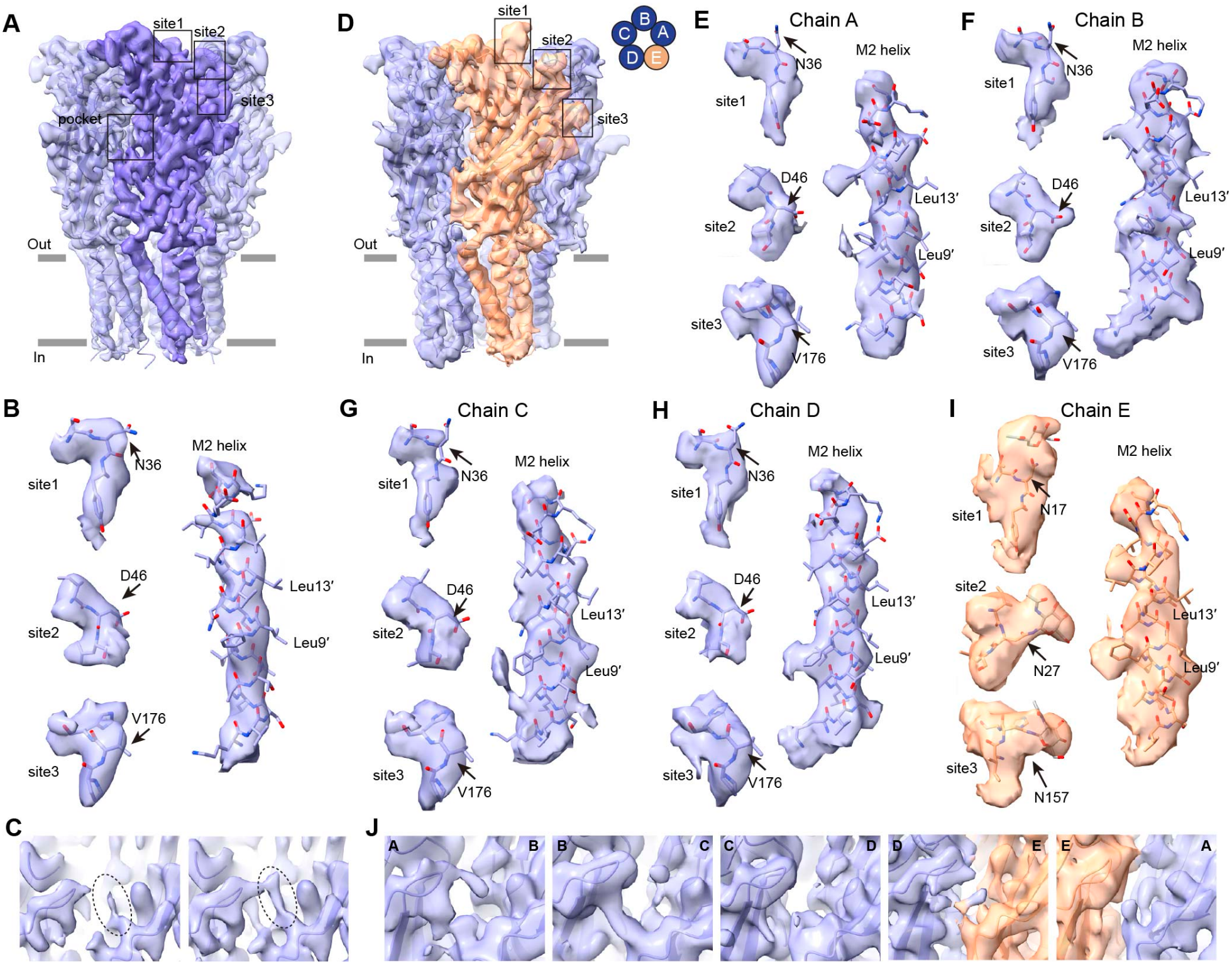
Cryo-EM density features in CR918 homomer and CRT1-918 heteromer. **(A)** Cryo-EM density of CR918 homomer. **(B)** Cryo-EM density of the glycosylation sites and M2 helix in the CR918 homomer (threshold level of 0.09). No glycosylation density is observed at any of the three sites. The M2 helix density reveals only the approximate position of the helix, with no clearly resolved side chains. **(C)** Cryo-EM density in CR918 homomer binding pocket displayed at two different threshold levels (0.1, left; 0.08, right). The weak density in the pocket may be due to contamination by CRT1 particles with bound DDM. **(D)** Cryo-EM density of the 4:1 CR918-CRT1 heteromer, with CR918 subunits in blue and CRT1 subunit in wheat. **(E-I)** Cryo-EM density of the glycosylation sites and M2 helices in the five subunits of the 4:1 CR918-CRT1 heteromer. Glycan density is observed only in chain E, supporting its assignment as the CRT1 subunit. All M2 helices are poorly resolved. **(J)** No density like in the CR918 homomer binding pocket (threshold level of 0.08) is observed in the five pockets of the CR918-CRT1 heteromer. However, contamination cannot be completely ruled out due to the lower resolution.

**Extended data Figure 9.**
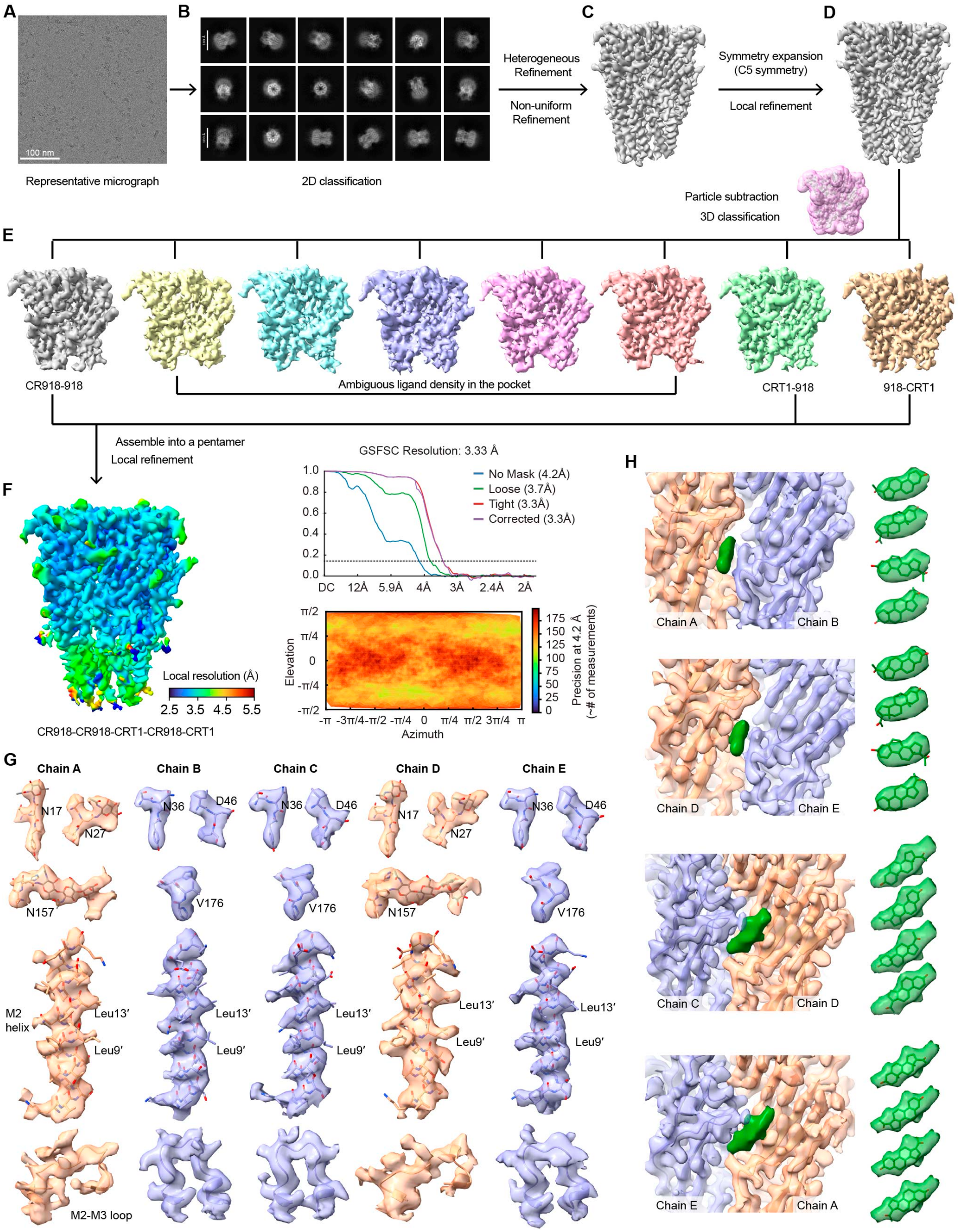
Data processing and density features for progesterone bound CRT1-918 structure. **(A)** Representative cryo-electron micrographs from CRT1-918-progesterone dataset. **(B)** Representative 2D classes from the final selected 2D classes of CRT1-918-progesterone heteromer. **(C-D)** Workflow of symmetry expansion and particle subtraction. **(E)** Classes corresponding to individual interfaces, including the well-resolved 918-918, CRT1-918, and 918-CRT1 interfaces. **(F)** Unsharpened map of 918-918-CRT1-918-CRT1 (threshold level of 0.1) colored by local resolution. Fourier shell correlation (FSC) plot indicates the resolution at FSC = 0.143 and angular distribution plot indicates particle orientation preferences. **(G)** Cryo-EM density of the glycosylation sites (threshold level of 0.1), M2 helices (threshold level of 0.08) and M2-M3 loop (threshold level of 0.08) in the five subunits. Glycan density and the side-chain densities of Leu9′ and Leu13′ are well resolved in the CRT1 subunits (chains A and D). **(H)** Cryo-EM density of progesterone (threshold level of 0.1) in the two CRT1-918 interfaces and two 918-CRT1 interfaces. Progesterone can be fitted into the density in several different poses.

**Extended data Figure 10.**
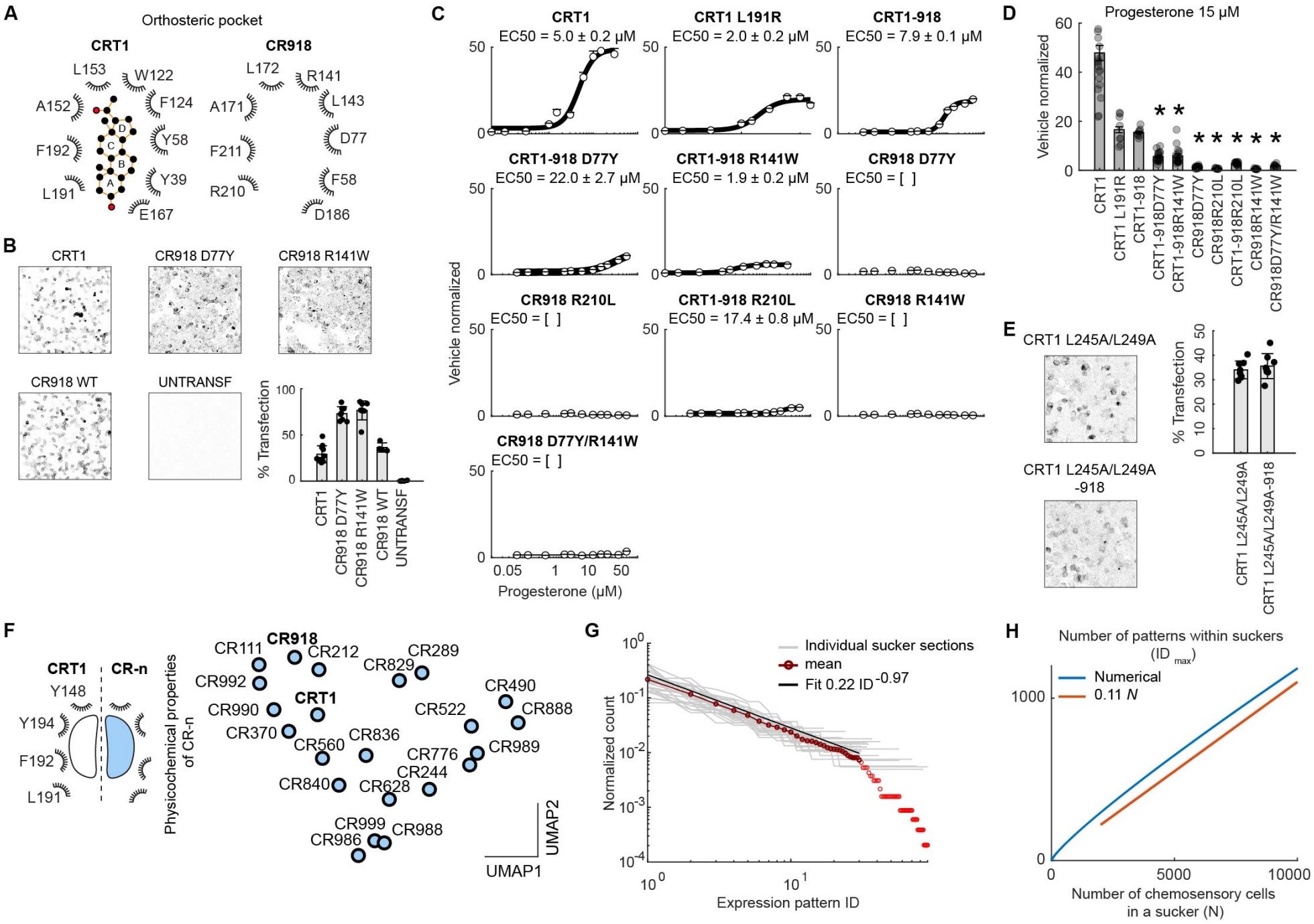
CRT1-918 binding pocket mutagenesis. **(A)** Molecular map for CRT1 and CR918 homomeric binding pockets. CRT1 is shown coordinating progesterone. **(B)** *Top*, representative images of hemagglutinin (HA)-tagged CRs labeled with an anti-HA antibody to validate protein expression in CR918 mutants. Immunostaining was absent in untransfected cells. *Bottom*, bar plot showing the transfection rates for the CRT1 and CR918 wild-type receptors and CR918 mutants. (**C)** Progesterone dose-response activity relationships for the wild type and mutant receptors indicated in each plot. n= 8-16 replicates. **(D)** Bar plot with peak progesterone (15 µM) response for wild type and mutant receptors. n= 8 replicates. n= 8-16 replicates. Asterisks indicate a significant difference between the response of wild type CRT1 and the response of mutant receptors (p< 0.001, Kruskal-Wallis test followed by Dunnett multiple comparison). **(E)** Representative images of HA-tagged CRs labeled using an anti-HA-tag antibody to validate protein expression of CRT1 pore mutants (left). Bar plot showing the transfection rate for the CRT1 pore mutants (right). n= 8 replicates. **(F)** UMAP projection of the mean physicochemical properties (hydrophobicity, residue volume, hydrogen donor bound count and hydrogen acceptor count) of the residues predicted to form the binding pocket across the different CR genes showing the overall diversity in binding pocket environments across CR genes. **(G)** Histogram of CR coexpression pattern ID within each sucker cup section (grey), average histogram (red) and power law fit *n*~*ID*^−0.97^ (black); pattern IDs are ranked by decreasing abundance within the section; *n* is the number of cells expressing a specific pattern; cell counts are normalized by the number of cells imaged in the section. **(H)** Number of distinct CR coexpression patterns within each sucker extrapolated from the power law in panel G: the blue line is the numerical extrapolation, and the red line is a linear guide to the eye. For *N*~10000, *ID*_*max*_ = 1430 distinct patterns (reported in **Fig. 5I**).

**Extended Data Video 1. Octopuses accept or reject agar cubes**. *O. bimaculoides* uses its arms to sample an agar cube infused with crab extract, accepts it, and brings it to its beak. When it encounters an agar cube infused with nootkatone, it releases it and moves away.

## Supplementary Information

### 1. MWC model for heteromeric receptors

This section derives Eq. (1) of the *Methods*, the heteromer activation threshold, from the Monod-Wyman-Changeux (MWC) treatment of ligand-gated channels^1^, which is stated for a homomeric channel. Our receptors are heteromers: a ring of k_sub_ subunits 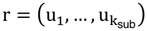 drawn from a pool of n_genes_ gene products, binding the ligand at the interface between neighboring subunits. Each subunit presents two chemically distinct faces, “+” and “−”, so the ring has k_sub_ pockets, pocket i formed by the “+” face of u_i_ and the “−” face of u_i+1_. Because the faces differ, 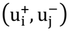 and 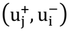 are generally distinct pockets (**Fig. 1**).

**Figure S1.**
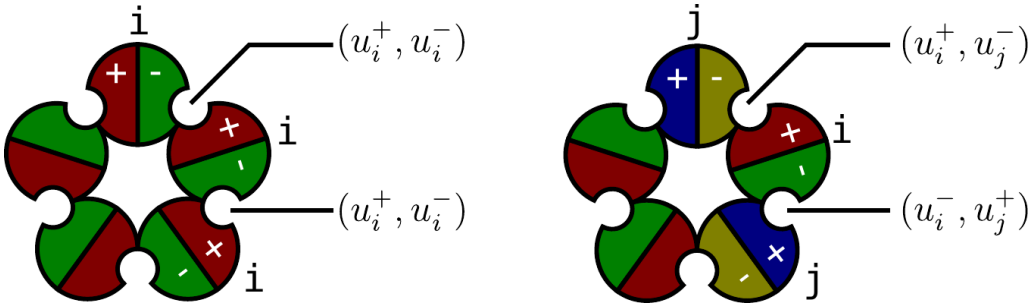
Heteropentameric receptor ring, subunits shown with their two structurally distinct faces. Each ligand binding pocket sits at the interface between the “+” face of one subunit and the “−” face of its neighbour. Homopentamers have one pocket type (left), heteropentamers have two (right).

For pocket i in conformation α ∈ {o, c}, ligand binding is 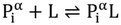, with dissociation constant 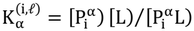. The equilibrium of each species concentration follows its Boltzmann weight, 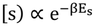, giving

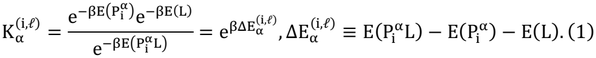

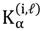 is thus set by the pocket’s binding free energy 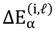 (β = 1 throughout, energies in units of k_B_T). This energy, not 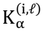 itself, is what we parametrize in the latent space (see *Methods*).

The channel is two-state, open (C_o_) or closed (C_c_), with intrinsic energies E_o_ = 0 and E_c_ = ϵ_r_ (the leakiness). Within a conformation, each pocket independently is empty (weight 1) or ligand-bound 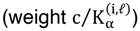. Summing over the 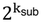 occupancy microstates gives the partition function:

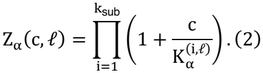

Identical pockets recover the homomer form 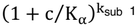. Distinct pockets keep the full product. Weighting each conformation by its Boltzmann factor,

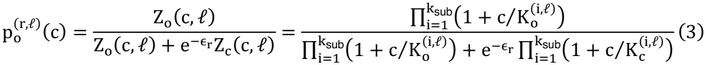

is the heteromeric opening probability.

Eq. (3) is degenerate to fit directly: Einav and Phillips 2017 shows, via the Hessian of p_o_ in (ϵ_r_, ΔE_o_, ΔE_c_), that one eigendirection is “sloppy”, only the combination 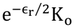 is identifiable. We absorb 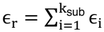 evenly into a rescaled affinity,

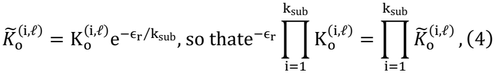

reducing Eq. (3) to

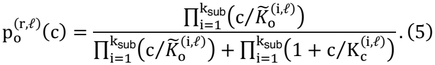

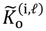, not 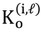 and ϵ_r_ separately, is the physically meaningful affinity used throughout.

We reduce Eq. (5) further to a strict threshold, c^*^ at p_o_= 1/2, dropping the closed-state affinities 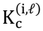 and leaving one free affinity per pocket-ligand pair. Setting p_o_(c^*^) = 1/2 in Eq. (5) balances the two branches,

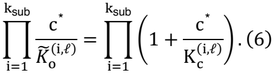

For a “good” channel, 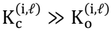, so near threshold 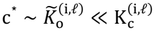 and each right-hand factor → 1. Eq. (6) then gives 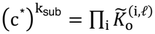, the geometric mean of the pockets’ rescaled affinities,

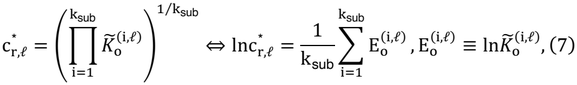

which is Eq. (1) of the *Methods*, the receptor activating once c exceeds 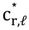.

### 2. Form of the affinity kernel

The *Methods* section sets the pocket open-state energy to the saturating Gaussian radial basis function 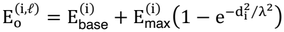 of the pocket-ligand distance d_i_. We motivate this form here. The energy must saturate rather than grow without bound with d_i_: a ligand far from the pocket in morphochemical space simply fails to engage it, at a bounded energetic cost, whereas an unbounded (e.g. purely quadratic) penalty would make distant ligands increasingly repulsive, which is unphysical. The Gaussian kernel caps the cost at 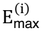 as d_i_ → ∞, so 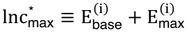 is the largest threshold a mismatched ligand can produce.

Near a good match the kernel still recovers the expected harmonic well: for d_i_ ≪ λ,

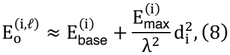

so λ controls both the curvature of that well and, through the exponential, the distance beyond which the ligand is treated as fully mismatched. It is in this sense that λ is the length scale of the morphochemical space.

**Figure S2.**
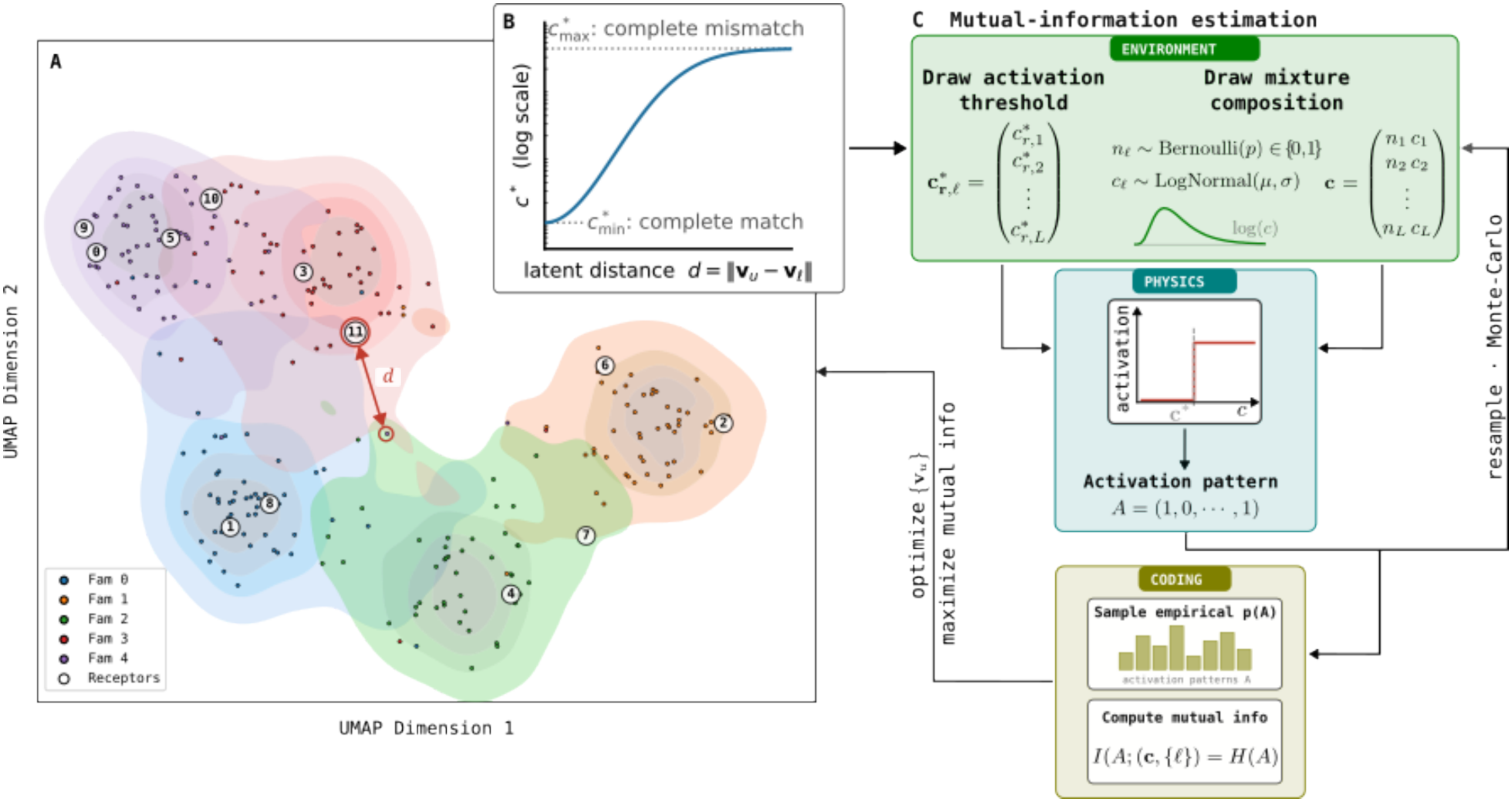
Pipeline for estimating the mutual information of the array. (A) Two-dimensional UMAP projection of the D-dimensional morpho-chemical latent space. Ligands (dots) are colored by chemical family, receptors (open circles) are numbered. The affinity of a receptor for a ligand is set by their distance *d* =∥*v*_*i*_ −*v*_*l*_ ∥(red arrow). (B) Activation threshold 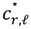 as a function of d, saturating between 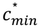 at complete match and 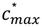 at complete mismatch. (C) Monte Carlo loop. The environment draws the per-receptor threshold vector 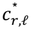 over the L ligands and a mixture *c* = (*M*_1_*c*_1_, …, *M*_*L*_*c*_*L*_), with *M*_*i*_ the presence mask and concentration *c*_*l*_ ~ LogNormal(*logμ*_*c,l*_, *σ*_*c,l*_). The physics step turns this into a binary activation pattern *A* = (*A*_1_, …, *A*_*R*_). Repeating over sensing events builds the empirical distribution *p*(*A*), from which the mutual information I(A; (c, {*l*})) = H(A) is computed. The receptor vectors {*v*_*i*_} are then optimized to maximize it.

Parameters defining the environment.

| Symbol | Meaning |
|---|---|
| L | number of ligands in the fixed pool |
| n<sub>families</sub> | number of chemical families |
| D | latent space dimension |
| σ<sub>shape</sub> | spread of a family’s Gaussian |
| d<sub>fam</sub> | average distance between family centers |
| *μ<sub>S</sub>* | mean number of ligands per sniff |
| (*μ<sub>c,ℓ</sub>*, *σ<sub>c,ℓ</sub>*) | concentration distribution of ligand *ℓ* |
| *σ*<sub>noise</sub> | observation noise on a ligand’s coordinate |
| *λ* | Morpho-chemical length scale (**Sec. 2**) |

### 3. The perfect-array regime

The main text reports all results in the perfect-array regime, where the homomer array reaches *H*(*A*) = *R* and *H*(*A*) is insensitive to the precise environment parameters. This section explains why such a regime exists and justifies the parameter windows.

*H*(*A*) can depend on every environment parameter and on *R*. A homomer-heteromer comparison is only meaningful once we know the environment is not what limits the entropy. We therefore seek a regime where none of the three mechanisms below binds, in which the homomer array reaches its architectural ceiling *H*(*A*) = *R*. Once none of them limits *H*(*A*), the only remaining control on it is the receptor array’s own architecture, exactly what we want to isolate. This regime coincides with a window in which *H*(*A*) becomes insensitive to the precise value of each parameter: once no mechanism binds, moving a parameter within the window cannot change the outcome.

In this same window, heteromer arrays of the same *R* do not reach *R* (main text). Since the homomer array already does, throughout it, neither the environment nor the optimization can explain the heteromer shortfall. Any gap is therefore a property of the heteromeric array itself, its subunit-sharing chemical correlations.

Even for the homomer array, *H*(*A*) can fall below *R* outside the window, for three distinct reasons.

i. Statistical. *A* is a deterministic, noiseless function of the sniff, so *H*(*A*) ≤ *H*(sniff), the entropy of the sniff itself, which ligands are present and at what concentration: a deterministic map cannot create entropy. If the sniff carries little entropy, too sparse or too few ligands, *H*(sniff) binds before *R* does.
ii. Geometric. Reaching *H*(*A*) = *R* needs *R* receptors whose regions of high affinity, “balls” of radius ~ *λ* around each receptor’s position in latent space, realize *R* mutually decorrelated, half-activation dichotomies of the ligand pool^2^. Whether they can is a question of the receptor family’s expressive power in *D* dimensions.
iii. Numerical. The first two mechanisms are properties of the physical model. The gradient-based optimization can separately fail for concrete numerical reasons: an infeasible batch size, an intractable gradient, or a latent dimension *D* too large to fit in memory.

These mechanisms set the windows of the *Methods*. The statistical mechanism requires *μ*_*S*_ and *L* not too small. The geometric mechanism sets the windows on 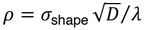 and *d*_fam_/*λ*: below them, ligands within a family share one receptor’s ball and only family identity is resolvable. Above them, each ball covers at most one ligand and the realizable dichotomies collapse. The numerical mechanism sets the range of *D*: we scale 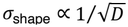 to hold *ρ* fixed, so *D* is free of the geometric window, and larger *D* only makes the evaluation heavier, so we take the smallest *D* the geometric mechanism allows.

The geometric mechanism is a classifier-capacity statement. For linear classifiers, hyperplanes, any *D* + 1 points in general position in *R*^*D*^ can be split into any of their 2^*D*+1^ dichotomies, but this guarantee is lost beyond *D* + 1 points: this maximal number of arbitrarily separable points is the Vapnik-Chervonenkis (VC) dimension, *D* + 1 for a hyperplane^3^. Our receptors are not hyperplanes, but “ball” classifiers responding to ligands within *λ* of their position, generally less constrained by *D* than a hyperplane since the induced feature space is effectively infinite-dimensional. Increasing *D* can therefore only make the classifier at least as capable, never less.

### 4. Bracketing the joint Shannon entropy

The *Methods* estimates *H*(*A*) with the Kolchinsky-Tracey lower and upper bounds. This section derives them and explains why exact evaluation is intractable and why the bracket tightens as the array is optimized.

Exact evaluation of *H*(*A*) = − ∑_*A*_ *p* (*A*)*log*_2_*p*(*A*) requires the joint probability of all 2^*R*^ activation patterns. Computing it from a batch of *B* sniffs needs, for each sniff, a length-2^*R*^ tensor built by an outer product across the *R* per-receptor probabilities, so the computation holds a (*B*, 2^*R*^) tensor in memory regardless of *B*. Reliable coverage further needs *B* ~ 2^*R*^ sniffs, one per pattern, at which point the tensor has (2^*R*^)^2^ = 2^2*R*^ entries, 2^2*R*+2^ bytes at float32. At *R* = 15 this is 2^32^ bytes, 4 GiB, comfortable on an 80 GB A100. Each extra receptor quadruples it: by *R* = 18 it is 2^38^ bytes, 256 GiB, beyond any single GPU. We need an estimator that does not build a 2^*R*^-sized tensor once *R* grows past the high teens.

We first reformulate *H*(*A*) as the entropy of the activation pattern averaged over sniffs. Index the *B* sniffs in a batch by *i* = 1, …, *B*, and let *C* be the (uniform) label of which sniff produced a given sample of *A. A*_*i, r*_ ≡ *p*(*r*|sniff_*i*_) is receptor *r*’s activation probability for sniff *i*: conditional on sniff *i*, the receptors are independent Bernoulli variables,

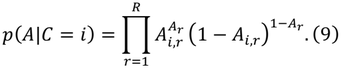

Each *A*_*i, r*_ already combines every ligand of sniff *i* through the drive sum (see *Methods*), so component *i* is the array’s response to that one sniff. Averaging over the batch,

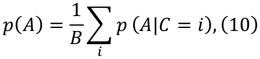

gives *p*(*A*) as a mixture, in the statistical sense, of these *B* components.

By definition of mutual information,

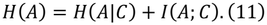

The first term is cheap: it is the entropy of the product-Bernoulli distribution of Eq. (9), averaged over the batch,

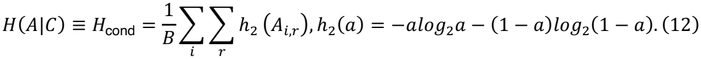

The second term, *I*(*A*; *C*), is exactly as hard as *H*(*A*) itself: it asks how distinguishable the *B* components are, which still needs the full joint distribution. Kolchinsky and Tracey give certified upper and lower bounds on it from pairwise affinities between components alone^4^, avoiding the 2^*R*^ tensor. Writing *A*_*i*_ ≡ (*A*_*i*,1_, …, *A*_*i,R*_):

- Lower bound, from the Bhattacharyya affinity between sniffs *i* and *j*,

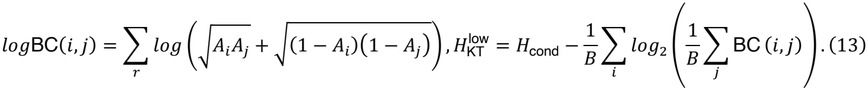
- Upper bound, from minus the Kullback-Leibler divergence between the same product-Bernoulli components,

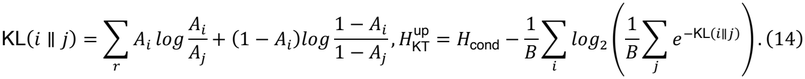

Both bounds have the form *H* _cond_ + (estimate of*I*(*A*; *C*)), with *I*(*A*; *C*) ≤ *H*(*C*) = *log*_2_ *B* since *C* is uniform over the *B* sniffs. 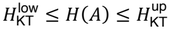 is a certified bracket for any *B*. It tightens to zero width exactly as the array approaches the perfect-array regime: pushing different sniffs to activate disjoint, sharply defined sets of receptors, through decorrelation and threshold sharpening, is the same objective the optimization already pursues to maximize *H*(*A*). The better the array performs, the more precisely we can measure how well it performs.

**Supplemental Information Table 1:**

| CRT1 Hits |  |
| Tocris Catalog # | Name |
|---|---|
| 7841 | Imipramine hydrochloride |
| 369 | W-7 hydrochloride |
| 431 | ML 9 hydrochloride |
| 589 | PRE-084 hydrochloride |
| 593 | NPPB |
| 7667 | Pimavanserin |
| 5308 | ASP 2535 |
| 671 | AH 6809 |
| 685 | Diltiazem hydrochloride |
| 741 | GF 109203X |
| 764 | SNC 80 |
| 767 | Bifemelane hydrochloride |
| 778 | ICI 199,441 hydrochloride |
| 905 | Rolipram |
| 911 | Glibenclamide |
| 921 | SB 205607 dihydrobromide |
| 942 | NS 398 |
| 991 | RS 39604 hydrochloride |
| 999 | Tamoxifen citrate |
| 1114 | CGP 37157 |
| 1130 | LY 294002 hydrochloride |
| 1141 | Dibutyryl-cAMP, sodium salt |
| 1202 | SB 203580 |
| 1226 | Etoposide |
| 1332 | Roscovitine |
| 1453 | Clemastine fumarate |
| 1479 | Mifepristone |
| 1511 | SR 59230A hydrochloride |
| 1530 | Lovastatin |
| 1545 | (R)-(+)-Bay K 8644 |
| 1546 | (S)-(-)-Bay K 8644 |
| 1588 | Indatraline hydrochloride |
| 1614 | SB 431542 |
| 1661 | SB 206553 hydrochloride |
| 1671 | PD 102807 |
| 1692 | Cilostazol |
| 1694 | Ibudilast |
| 1742 | R-96544 hydrochloride |
| 1944 | Loratidine |
| 1965 | Simvastatin |
| 1982 | Reboxetine mesylate |
| 1999 | Linopirdine dihydrochloride |
| 2004 | Isradipine |
| 2018 | Mirtazapine |
| 2072 | Aminopurvalanol A |
| 2095 | PNU 37883 hydrochloride |
| 2160 | Bax channel blocker |
| 2175 | Tetrabenazine |
| 2292 | AQ-RA 741 |
| 2299 | SCH 39166 hydrobromide |
| 2310 | SR 49059 |
| 2333 | JNJ 16259685 |
| 2385 | AMN 082 dihydrochloride |
| 2392 | JTE 013 |
| 7372 | CDK8/19i |
| 2481 | JTC 801 |
| 2506 | SSR 69071 |
| 2514 | L-161,982 |
| 2539 | IKK 16 |
| 2558 | 10-DEBC hydrochloride |
| 2571 | Amlodipine besylate |
| 2641 | L-368,899 hydrochloride |
| 2664 | Cabergoline |
| 2685 | Carvedilol |
| 2705 | Liarozole dihydrochloride |
| 2726 | SB 258719 hydrochloride |
| 2727 | Zoniporide dihydrochloride |
| 7156 | WQ 1 |
| 2748 | KF 38789 |
| 2757 | UCB 35625 |
| 5355 | TC-G 1008 |
| 2849 | SecinH3 |
| 2870 | BMS 299897 |
| 2893 | CP 96345 |
| 3610 | (R)-DRF053 dihydrochloride |
| 2924 | NBMPR |
| 2964 | Doxazosin mesylate |
| 2972 | A 438079 hydrochloride |
| 3000 | Iressa |
| 3041 | CP 809101 hydrochloride |
| 3093 | Dorsomorphin dihydrochloride |
| 3094 | Flavopiridol hydrochloride |
| 3100 | NBI 35965 hydrochloride |
| 3118 | Ranolazine dihydrochloride |
| 3133 | NE 100 hydrochloride |
| 3189 | SB 399885 hydrochloride |
| 3211 | SB 525334 |
| 3239 | PF 573228 |
| 3264 | GW 788388 |
| 3269 | SD 208 |
| 3297 | SSR 146977 hydrochloride |
| 3301 | NU 6140 |
| 6748 | PRX 07034 |
| 3347 | SNAP 94847 hydrochloride |
| 3351 | Selexipag |
| 3364 | BIX 01294 |
| 3368 | SB 271046 hydrochloride |
| 3371 | TCS OX2 29 |
| 3378 | EIPA |
| 3389 | Bicalutamide |
| 3410 | BMS 961 |
| 3528 | SCIO 469 hydrochloride |
| 3531 | AT 56 |
| 3535 | Sivelestat sodium salt |
| 3562 | LU AA33810 |
| 3567 | TC-S 7003 |
| 3569 | Xanomeline oxalate |
| 3570 | Z-Guggulsterone |
| 3573 | SB 612111 hydrochloride |
| 3581 | C 021 dihydrochloride |
| 3605 | (R)-CR8 |
| 3642 | Src I1 |
| 3667 | SR 3677 dihydrochloride |
| 3701 | A 740003 |
| 3706 | FR 180204 |
| 3718 | AS 1949490 |
| 3722 | Reversan |
| 3726 | GSK 429286 |
| 3743 | BF 2649 hydrochloride |
| 3745 | RN 1747 |
| 3768 | Sunitinib malate |
| 3784 | Sildenafil Citrate |
| 3798 | Losartan potassium |
| 3803 | VER 155008 |
| 3815 | R 568 hydrochloride |
| 3823 | ER 50891 |
| 3869 | TCS 2002 |
| 3872 | EHT 1864 |
| 7405 | TWS 119 |
| 3887 | PG 01037 dihydrochloride |
| 3904 | WAY 208466 dihydrochloride |
| 3914 | A 419259 trihydrochloride |
| 3915 | VX 745 |
| 3938 | TCS 5861528 |
| 3948 | Terfenadine |
| 3959 | YIL 781 hydrochloride |
| 3963 | AZM 475271 |
| 3968 | AZD 5438 |
| 3986 | SR 58611A hydrochloride |
| 4009 | GSK 269962 |
| 4013 | L 760735 |
| 4032 | PF 4708671 |
| 4057 | Flupenthixol dihydrochloride |
| 4067 | YK 4-279 |
| 4102 | Mycophenolate mofetil |
| 4117 | Bepridil hydrochloride |
| 4165 | Gisadenafil besylate |
| 4206 | Valdecoxib |
| 4228 | A 286982 |
| 4256 | Tiagabine hydrochloride |
| 4268 | Ro 1138452 hydrochloride |
| 4278 | PF 431396 |
| 4281 | PF 4800567 hydrochloride |
| 4289 | RP 001 hydrochloride |
| 4306 | INCB 3284 dimesylate |
| 4414 | TP 003 |
| 4423 | CHIR 99021 |
| 4453 | GDC 0879 |
| 6784 | FTBMT |
| 4510 | SHA 68 |
| 4528 | (+/-)-NBI 74330 |
| 4593 | GSK J1 |
| 4701 | EC 144 |
| 4625 | TC OT 39 |
| 4647 | GR 203040 |
| 4650 | I-BET 151 dihydrochloride |
| 6195 | SSR 149415 |
| 4735 | Quetiapine hemifumarate |
| 4746 | ML SA1 |
| 4767 | WAY 316606 hydrochloride |
| 4780 | VUF 11207 fumarate |
| 4793 | CE3F4 |
| 4809 | DSR 6434 |
| 4845 | A 939572 |
| 4854 | ML 00253764 hydrochloride |
| 4888 | KHS 101 hydrochloride |
| 4899 | ML 120B dihydrochloride |
| 6153 | JQEZ5 |
| 4907 | SN 2 |
| 6931 | AF 64394 |
| 4962 | SB 204990 |
| 4968 | CCT 241533 dihydrochloride |
| 4970 | BMS 688521 |
| 4977 | RN 1 dihydrochloride |
| 4978 | Pyrintegrin |
| 4986 | K 02288 |
| 7454 | Cediranib |
| 5051 | BIO 5192 |
| 5066 | ICA 121431 |
| 5068 | ITD 1 |
| 5072 | PFI 3 |
| 5087 | TC NTR1 17 |
| 5096 | AdipoRon hydrochloride |
| 5106 | GSK 2193874 |
| 5107 | GSK 2606414 |
| 5111 | GSK 1838705 |
| 5129 | TC-G 1005 |
| 5132 | UNC 0642 |
| 5133 | GKA 50 |
| 5140 | GSK 2830371 |
| 5166 | Perhexiline maleate |
| 5181 | Tolvaptan |
| 5189 | GSK 2837808A |
| 5190 | FRAX 486 |
| 5206 | JJKK 048 |
| 5232 | AZ 191 |
| 5240 | TC-S 7006 |
| 7082 | DL 175 |
| 5262 | PF 5274857 hydrochloride |
| 5266 | BAZ2-ICR |
| 5272 | MK 0677 |
| 5282 | SAG 21k |
| 5299 | JNJ 47965567 |
| 5303 | GSK 2194069 |
| 5324 | M8 B hydrochloride |
| 5325 | Rosiglitazone |
| 5332 | SP 141 |
| 5338 | PK-THPP |
| 5356 | SGX 523 |
| 5391 | SPP 86 |
| 5393 | ERK5-IN-1 |
| 5406 | ONO 8130 |
| 5413 | WH-4-023 |
| 5438 | NTRC 824 |
| 5449 | Erastin |
| 5496 | LP 99 |
| 5497 | ent-LP 99 |
| 5550 | E 2012 |
| 5589 | WAY 181187 oxalate |
| 5614 | AZD 2066 |
| 5621 | GLPG 0974 |
| 5632 | AZ Dyrk1B 33 |
| 5653 | JW 74 |
| 5693 | VU 0409551 |
| 5699 | IP7e |
| 5707 | RA 839 |
| 5730 | A 127722 |
| 6791 | BC-LI-0186 |
| 5802 | A37 |
| 5815 | SCH 336 |
| 5843 | AX 15836 |
| 5844 | JZP 430 |
| 5914 | AM 0902 |
| 5920 | LG 100268 |
| 5922 | CRT 0066854 hydrochloride |
| 5931 | PF 05089771 |
| 5934 | NCT 501 hydrochloride |
| 7741 | STING agonist C53 |
| 5952 | PDD 00017273 |
| 5984 | LY 2955303 |
| 6000 | TP 472 |
| 6029 | FRAX 597 |
| 6053 | LDN 193189 dihydrochloride |
| 6075 | Nutlin 3a |
| 6085 | AZD 1283 |
| 6099 | Lalistat 2 |
| 6115 | PF 06273340 |
| 6116 | BHPI |
| 6156 | VH 298 |
| 6157 | cis VH 298 |
| 6171 | MLS 1547 |
| 6174 | CVT 313 |
| 6180 | NMS 873 |
| 6198 | GSK 6853 |
| 6203 | GSK 9311 hydrochloride |
| 6245 | SM 16 |
| 6248 | EHop 016 |
| 6258 | CC 401 dihydrochloride |
| 6320 | ESI 05 |
| 6330 | AZ 5704 |
| 6336 | Trazodone hydrochloride |
| 6347 | PF 04628935 |
| 6349 | Pelitinib |
| 6353 | UoS 12258 |
| 6387 | A 485 |
| 6407 | Fendiline Hydrochloride |
| 6435 | ML 323 |
| 6439 | JNJ 0966 |
| 6454 | LY 2603618 |
| 6470 | A 410099.1 |
| 6482 | XMU MP 1 |
| 6486 | Aprepitant |
| 6492 | GSK872 |
| 6508 | GSK 1702934A |
| 6520 | Abiraterone acetate |
| 6534 | TH 5427 hydrochloride |
| 6578 | GT 949 |
| 6663 | Silodosin |
| 6668 | ML 184 |
| 6712 | A 77-01 |
| 6739 | YNT 185 |
| 6755 | Darapladib |
| 6758 | CLP 290 |
| 6764 | B 973B |
| 6793 | Dasatinib |
| 6803 | MRK 740 |
| 6813 | Ibrutinib |
| 6819 | Mefloquine hydrochloride |
| 6830 | Conivaptan hydrochloride |
| 6859 | FITM |
| 6908 | TR 14035 |
| 6928 | VU 6001966 |
| 6976 | JNJ 10198409 |
| 7027 | LY 2033298 |
| 7064 | Ruxolitinib |
| 7226 | Remdesivir |
| 7231 | EIDD 1931 |
| 7280 | GRL 0617 |
| CR840 Hits |  |
| Tocris Catalog # | Name |
| 593 | NPPB |
| 921 | SB 205607 dihydrobromide |
| 991 | RS 39604 hydrochloride |
| 1003 | L-741,626 |
| 2190 | SR 27897 |
| 1746 | Nemonapride |
| 1808 | E-4031 dihydrochloride |
| 1955 | Ritanserin |
| 1980 | L-817,818 |
| 1985 | PNU 142633 |
| 1991 | MPP dihydrochloride |
| 2072 | Aminopurvalanol A |
| 2160 | Bax channel blocker |
| 2161 | NSC 23766 |
| 7285 | DCLK1-IN-1 |
| 2197 | L-755,507 |
| 2348 | Gavestinel |
| 2458 | ZM 447439 |
| 2481 | JTC 801 |
| 2506 | SSR 69071 |
| 2507 | J 104129 fumarate |
| 2539 | IKK 16 |
| 2558 | 10-DEBC hydrochloride |
| 2606 | PD 144418 oxalate |
| 2665 | BMS 191011 |
| 2685 | Carvedilol |
| 2688 | CPT 11 |
| 2726 | SB 258719 hydrochloride |
| 7156 | WQ 1 |
| 2757 | UCB 35625 |
| 5355 | TC-G 1008 |
| 2952 | CI 994 |
| 2964 | Doxazosin mesylate |
| 6390 | SAG dihydrochloride |
| 3044 | PD 173074 |
| 3081 | Nafamostat mesylate |
| 3093 | Dorsomorphin dihydrochloride |
| 3094 | Flavopiridol hydrochloride |
| 3193 | Camostat mesylate |
| 3319 | ARL 17477 dihydrochloride |
| 3323 | AZ 10606120 dihydrochloride |
| 6748 | PRX 07034 |
| 3364 | BIX 01294 |
| 3573 | SB 612111 hydrochloride |
| 3581 | C 021 dihydrochloride |
| 3722 | Reversan |
| 3724 | PD 161570 |
| 3768 | Sunitinib malate |
| 3785 | PD 166285 dihydrochloride |
| 3904 | WAY 208466 dihydrochloride |
| 3959 | YIL 781 hydrochloride |
| 3963 | AZM 475271 |
| 3994 | AZ 3146 |
| 4021 | JNJ 7777120 |
| 4048 | BINA |
| 4128 | Bisindolylmaleimide II |
| 7542 | SJ 1008066 |
| 4273 | LRRK2-IN-1 |
| 4277 | PF 477736 |
| 4343 | UNC 0638 |
| 4361 | Bosutinib |
| 4434 | Wiskostatin |
| 4481 | Ki 20227 |
| 7482 | NVS MLLT-1 |
| 4507 | ML 218 hydrochloride |
| 4541 | SGC 0946 |
| 4603 | LUF 5834 |
| 4625 | TC OT 39 |
| 4630 | SB 747651A dihydrochloride |
| 4780 | VUF 11207 fumarate |
| 4809 | DSR 6434 |
| 6981 | TL 0259 |
| 4842 | BIX 02189 |
| 4888 | KHS 101 hydrochloride |
| 4904 | UNC 1999 |
| 6153 | JQEZ5 |
| 4968 | CCT 241533 dihydrochloride |
| 4977 | RN 1 dihydrochloride |
| 5013 | AC 710 |
| 7454 | Cediranib |
| 5077 | DDR1-IN-1 dihydrochloride |
| 7198 | JHU 37160 |
| 5088 | TC-S 7004 |
| 5096 | AdipoRon hydrochloride |
| 5132 | UNC 0642 |
| 5199 | AZD 7762 hydrochloride |
| 5202 | Furamidine dihydrochloride |
| 5232 | AZ 191 |
| 5258 | BMS 309403 |
| 5282 | SAG 21k |
| 5393 | ERK5-IN-1 |
| 5424 | Deltarasin |
| 5589 | WAY 181187 oxalate |
| 5592 | LCB 03-0110 dihydrochloride |
| 5622 | HTH 01-015 |
| 5678 | RN 9893 hydrochloride |
| 5742 | AZ PFKFB3 67 |
| 5754 | PF 543 hydrochloride |
| 5802 | A37 |
| 5843 | AX 15836 |
| 5906 | Imatinib mesylate |
| 5920 | LG 100268 |
| 6005 | PF 3758309 dihydrochloride |
| 6025 | (S)-Crizotinib |
| 6114 | PF 06409577 |
| 6171 | MLS 1547 |
| 6670 | TP 238 |
| 6198 | GSK 6853 |
| 6202 | Vilazodone hydrochloride |
| 6230 | Rucaparib camsylate |
| 6231 | Dacomitinib |
| 6245 | SM 16 |
| 6248 | EHop 016 |
| 6249 | Givinostat hydrochloride |
| 6258 | CC 401 dihydrochloride |
| 6336 | Trazodone hydrochloride |
| 6347 | PF 04628935 |
| 6351 | (R)-ZINC 3573 |
| 6454 | LY 2603618 |
| 6538 | PF 04449913 maleate |
| 6755 | Darapladib |
| 6760 | Raphin 1 |
| 6789 | K 03861 |
| 6793 | Dasatinib |
| 6803 | MRK 740 |
| 6812 | Afatinib dimaleate |
| 6830 | Conivaptan hydrochloride |
| 6857 | BAY 293 |
| 6889 | ML 418 |
| CR999 Hits |  |
| Tocris Catalog # | Name |
| 5308 | ASP 2535 |
| 741 | GF 109203X |
| 760 | AM 580 |
| 911 | Glibenclamide |
| 1244 | KB-R7943 mesylate |
| 2190 | SR 27897 |
| 1426 | PPT |
| 1479 | Mifepristone |
| 1513 | CGP 7930 |
| 1530 | Lovastatin |
| 1546 | (S)-(-)-Bay K 8644 |
| 1549 | CD 437 |
| 1965 | Simvastatin |
| 2002 | Ro 31-8220 mesylate |
| 2004 | Isradipine |
| 7285 | DCLK1-IN-1 |
| 2506 | SSR 69071 |
| 2539 | IKK 16 |
| 2580 | Tenidap |
| 2870 | BMS 299897 |
| 2979 | TCS PIM-1 1 |
| 3037 | SU 5416 |
| 3066 | L 006235 |
| 3239 | PF 573228 |
| 3295 | RG 108 |
| 3313 | rac BHFF |
| 3371 | TCS OX2 29 |
| 3724 | PD 161570 |
| 3726 | GSK 429286 |
| 2441 | JNJ 10191584 maleate |
| 3785 | PD 166285 dihydrochloride |
| 3803 | VER 155008 |
| 3872 | EHT 1864 |
| 3914 | A 419259 trihydrochloride |
| 3963 | AZM 475271 |
| 4128 | Bisindolylmaleimide II |
| 4414 | TP 003 |
| 4970 | BMS 688521 |
| 4978 | Pyrintegrin |
| 5053 | AC 186 |
| 5083 | QO 58 |
| 3302 | CD 3254 |
| 5129 | TC-G 1005 |
| 5166 | Perhexiline maleate |
| 5388 | RQ 00203078 |
| 5424 | Deltarasin |
| 5496 | LP 99 |
| 5517 | AMG PERK 44 |
| 5589 | WAY 181187 oxalate |
| 5622 | HTH 01-015 |
| 5692 | ITH 12575 |
| 5707 | RA 839 |
| 5737 | BAM 15 |
| 5742 | AZ PFKFB3 67 |
| 5832 | TGX 221 |
| 5920 | LG 100268 |
| 5934 | NCT 501 hydrochloride |
| 6025 | (S)-Crizotinib |
| 6116 | BHPI |
| 6231 | Dacomitinib |
| 6369 | GNE 9278 |
| 6491 | YM 155 |
| 6506 | PF 06551600 malonate |
| 6755 | Darapladib |
| 6760 | Raphin 1 |
| 6793 | Dasatinib |
| 6812 | Afatinib dimaleate |
| 6819 | Mefloquine hydrochloride |
| CR888 Hits |  |
| Tocris Catalog # | Name |
| 2190 | SR 27897 |
| 1661 | SB 206553 hydrochloride |
| 2559 | TPCA-1 |
| 4435 | TC-N 1752 |
| 4686 | Xanthohumol |
| 4862 | PPTN hydrochloride |
| 4970 | BMS 688521 |
| 6482 | XMU MP 1 |
| 6755 | Darapladib |
| 7027 | LY 2033298 |
| CR918 Hits |  |
| Tocris Catalog # | Name |
| 1448 | Formoterol hemifumarate |
| 1671 | PD 102807 |
| 1743 | Bay 11-7085 |
| 1780 | NNC 63-0532 |
| 1991 | MPP dihydrochloride |
| 2275 | TBB |
| 2392 | JTE 013 |
| 2506 | SSR 69071 |
| 2694 | PD 407824 |
| 3037 | SU 5416 |
| 3094 | Flavopiridol hydrochloride |
| 3624 | Adenosine |
| 3724 | PD 161570 |
| 3768 | Sunitinib malate |
| 3817 | MRK 016 |
| 3836 | JZL 184 |
| 3872 | EHT 1864 |
| 3948 | Terfenadine |
| 3968 | AZD 5438 |
| 4083 | 3F8 |
| 4277 | PF 477736 |
| 4434 | Wiskostatin |
| 4712 | Salmeterol xinafoate |
| 4773 | ESI 09 |
| 4865 | APY 29 |
| 5083 | QO 58 |
| 5356 | SGX 523 |
| 5517 | AMG PERK 44 |
| 6029 | FRAX 597 |
| 6116 | BHPI |
| 6701 | 1A-116 |
| 6766 | AC 1903 |
| 6793 | Dasatinib |
| 6899 | TH 257 |
| CRT1-918 Hits |  |
| Tocris Catalog # | Name |
| 1130 | LY 294002 hydrochloride |
| 1407 | PP 2 |
| 1991 | MPP dihydrochloride |
| 3503 | HLI 373 |
| 2275 | TBB |
| 2392 | JTE 013 |
| 2506 | SSR 69071 |
| 2539 | IKK 16 |
| 2662 | PHTPP |
| 2757 | UCB 35625 |
| 2964 | Doxazosin mesylate |
| 2972 | A 438079 hydrochloride |
| 2979 | TCS PIM-1 1 |
| 3093 | Dorsomorphin dihydrochloride |
| 3094 | Flavopiridol hydrochloride |
| 3136 | 2-Chloroadenosine |
| 3140 | PHA 767491 hydrochloride |
| 6422 | DREADD agonist 21 dihydrochloride |
| 3189 | SB 399885 hydrochloride |
| 3191 | GANT 61 |
| 3211 | SB 525334 |
| 3239 | PF 573228 |
| 6748 | PRX 07034 |
| 4759 | G-36 |
| 3368 | SB 271046 hydrochloride |
| 3410 | BMS 961 |
| 3706 | FR 180204 |
| 3724 | PD 161570 |
| 3768 | Sunitinib malate |
| 3785 | PD 166285 dihydrochloride |
| 3803 | VER 155008 |
| 3872 | EHT 1864 |
| 3915 | VX 745 |
| 3968 | AZD 5438 |
| 4085 | Nalmefene hydrochloride |
| 4277 | PF 477736 |
| 4355 | TC-F 2 |
| 4361 | Bosutinib |
| 4414 | TP 003 |
| 4625 | TC OT 39 |
| 4650 | I-BET 151 dihydrochloride |
| 4737 | CDDO Im |
| 4809 | DSR 6434 |
| 4865 | APY 29 |
| 4899 | ML 120B dihydrochloride |
| 4907 | SN 2 |
| 4986 | K 02288 |
| 7454 | Cediranib |
| 5083 | QO 58 |
| 5106 | GSK 2193874 |
| 7082 | DL 175 |
| 5262 | PF 5274857 hydrochloride |
| 5282 | SAG 21k |
| 5299 | JNJ 47965567 |
| 5338 | PK-THPP |
| 5356 | SGX 523 |
| 5393 | ERK5-IN-1 |
| 5406 | ONO 8130 |
| 5496 | LP 99 |
| 5589 | WAY 181187 oxalate |
| 5737 | BAM 15 |
| 5802 | A37 |
| 5952 | PDD 00017273 |
| 6180 | NMS 873 |
| 6230 | Rucaparib camsylate |
| 6330 | AZ 5704 |
| 6347 | PF 04628935 |
| 6349 | Pelitinib |
| 6435 | ML 323 |
| 6482 | XMU MP 1 |
| 6534 | TH 5427 hydrochloride |
| 6652 | NGI 1 |
| 6739 | YNT 185 |
| 6755 | Darapladib |
| 6793 | Dasatinib |
| 6812 | Afatinib dimaleate |
| 6908 | TR 14035 |

**Supplemental Information Table 2:** Cryo-EM data collection and refinement statistics.

| Data collection | CR918-DDM | CRT1-918-DDM (1:4) | CRT1-918-progester-one in nanodisc (2:3) |
|---|---|---|---|
| EM facility | PNCC Krios4 | PNCC Krios4 | PNCC Krios2 |
| Magnification (kx) | 105 | 105 | 130 |
| Voltage (kV) | 300 | 300 | 300 |
| Electron exposure (e<sup>-</sup>/Å<sup>2</sup>) | 50 | 50 | 50 |
| Defocus range (µm) | –0.8 to –2.0 | –0.8 to –2.0 | -0.8 to -1.8 |
| Pixel size (Å) | 0.83(0.415) | 0.83(0.415) | 0.9272 |
| Micrographs | 5,512 | 5,512 | 27,147 |
| Reconstruction |  |  |  |
| Initial particle number | 959,179 | 959,179 | 3,851,959 |
| Final particle number | 26,588 | 32,873 | 23,536 |
| Symmetry | C5 | C1 | C1 |
| Box size (pixels) | 350 | 350 | 256 |
| FSC threshold | 0.143 | 0.143 | 0.143 |
| Map resolution (Å) | 3.56 | 4.15 | 3.33 |
| Map sharpening B factor (Å<sup>2</sup>) | -75 | -75 | -25 |
| Refinement |  |  |  |
| Molprobity score | 1.34 | 1.56 | 1.43 |
| Clash score | 3.04 | 5.19 | 2.40 |
| Poor rotamers (%) | 0.00 | 0.00 | 0.00 |
| RMSD values |  |  |  |
| Bond lengths (Å) | 0.004 | 0.005 | 0.004 |
| Bond angles (°) | 0.702 | 0.845 | 0.653 |
| Ramachandran plot |  |  |  |
| Favored (%) | 96.33 | 95.89 | 94.75 |
| Allowed (%) | 3.67 | 4.11 | 5.25 |
| Outliers (%) | 0.00 | 0.00 | 0.00 |
| B factors (Å<sup>2</sup>) |  |  |  |
| Protein | 121 | 206 | 129 |
| Ligand | 95 | 175 | 135 |
| Model composition |  |  |  |
| Non-hydrogen atoms | 11,930 | 11,905 | 12,231 |
| Protein residues | 1,455 | 1,446 | 1457 |
| N-glycan | 10 | 13 | 20 |
| β-mannose | 0 | 0 | 2 |
| Mannose | 0 | 0 | 1 |
| Ligand | 0 | 0 | 4 |

